# SEAReg decodes multi-scale chromatin regulation from spatial epigenomics data across diverse tissues, modalities and developmental stages

**DOI:** 10.64898/2026.12.18.775202

**Authors:** Mingyu Xie, Dachang Dang, Kangning Dong, Shao-Wu Zhang, Shihua Zhang

## Abstract

Linking tissue organization to regulatory elements and transcription factors (TFs) remains challenging using spatial epigenomic data. Here, we present SEAReg, a multi-relational heterogeneous graph representation-learning framework that integrates spatial, epigenomic and sequence information to jointly embed tissue spots, genomic peaks and TF motifs in a shared latent space. SEAReg supports diverse spatial epigenomic analyses, including spatial domain identification, epigenomic signal imputation, inference of putative TF activity and spatial regulatory-program discovery. We apply SEAReg to spatial epigenomic datasets spanning mouse embryonic development, the postnatal mouse brain and the human tonsil, encompassing chromatin accessibility and profiles of H3K27ac, H3K4me3 and H3K27me3. SEAReg delineates spatial epigenomic domains, identifies domain-associated regulatory features, and reveals distinct spatial patterns of motif–peak associations across tissue interfaces. Cross-modality analysis of chromatin accessibility and H3K27ac prioritizes candidate enhancers and identifies putative TF–enhancer–target gene relationships in the postnatal mouse brain, while H3K4me3 and H3K27me3 profiles provide additional evidence for the chromatin states of target genes. Analysis of human tonsil reveals spatial regulatory programs associated with distinct B-cell states and receptor gene expression. Cross-stage integration of spatial chromatin accessibility data reveals spatiotemporal patterns of regulatory elements associated with pallial development in the embryonic mouse brain. Together, SEAReg provides a unified framework for decoding multi-scale chromatin regulation across tissue regions, cellular states and developmental stages.

## Introduction

Tissue organization and function are governed by spatial chromatin regulatory programs—coordinated patterns of regulatory elements and transcription factors (TFs) across tissue regions that shape downstream gene expression. Spatial transcriptomics maps gene expression within tissues but does not directly capture the chromatin states of noncoding regulatory elements^1^. Spatial epigenomics provides complementary information on chromatin accessibility and histone modifications while preserving tissue architecture, enabling the identification of candidate regulatory elements and characterization of their chromatin states^2,3^.

The sparsity of spatial epigenomic data poses substantial challenges for computational analysis. Existing methods have addressed different aspects of these challenges. SPEED^4^ employs deep matrix factorization to learn spot and peak representations for epigenomic signal denoising and imputation. Descart^5^ leverages spatial and chromatin relationships to identify spatially variable peaks and peak modules. INSTINCT^6^ integrates spatial epigenomic data across tissue sections to support spatial domain identification and annotation transfer. These methods support complementary analyses of spatial epigenomic data. They model spatial locations and epigenomic features without incorporating TF-associated sequence information, limiting insights into the potential functions of individual regulatory elements and their roles in gene regulation.

Single-cell chromatin accessibility methods have leveraged network diffusion^7^ to alleviate sparsity in cell embeddings and multi-tissue co-accessibility modeling^8^ to reconstruct *cis*-regulatory interaction networks. Sequence-informed representation learning offers a complementary strategy for linking regulatory elements to TFs. SIMBA^9^ jointly embeds cells and molecular features, including peaks and TF motifs, while CellSpace^10^ learns cell and *k*-mer representations from which peak and motif embeddings are derived. However, these methods were developed for single-cell data and do not explicitly incorporate tissue spatial organization, limiting their ability to characterize spatial patterns of regulatory elements and associated TF motifs. Together, these limitations highlight the need to integrate spatial relationships, epigenomic signals and TF-associated sequence information to characterize chromatin regulatory programs in their native tissue context.

To this end, we present SEAReg, a multi-relational heterogeneous graph representation-learning framework that jointly embeds tissue spots, genomic peaks and TF motifs in a shared latent space. We demonstrate the versatility of SEAReg across five analytical settings: (i) delineating anatomical domains and associated regulatory features in E13 mouse embryos; (ii) resolving fine-scale motif–peak spatial modules across the embryonic forebrain ventricular–neuronal interface; (iii) integrating spatial ATAC-seq and H3K27ac profiles in the postnatal mouse brain to prioritize candidate enhancers and infer regional TF–enhancer–target networks, with H3K4me3 and H3K27me3 providing complementary evidence for target gene chromatin states; (iv) linking peak and motif modules to B-cell states and receptor trajectories across human tonsil germinal centers; and (v) integrating four embryonic mouse brain stages to track spatiotemporal accessibility trajectories of pallial regulatory elements. Together, these applications demonstrate how SEAReg dissects spatial chromatin regulation across tissue regions, cellular states and developmental stages.

## Results

### Overview of SEAReg

SEAReg takes spatial epigenomic profiles (such as spatial ATAC-seq or histone modifications) as input to construct a binary spot–peak detection matrix. In sequence-informed analyses, TF motifs are scanned within peak sequences to generate a binary peak–motif occurrence matrix (**Fig. 1a**). Together with tissue spatial coordinates, these matrices define a heterogeneous graph comprising three node types (spots, peaks and TF motifs) and three edge types (spot–peak detections, peak–motif occurrences and within-section spot–spot spatial adjacencies). SEAReg then employs a two-layer multi-relational extension of LightGCN^11^ in which learnable node embeddings are updated through relation-specific message passing, with degree-based scaling balancing connectivity across edge types (**Methods** and **Supplementary Tables 1 and 2**). SEAReg uses a Bayesian personalized ranking (BPR) loss^12^, which contrasts observed spot–peak edges with sampled unobserved pairs so that detected signals receive higher predicted scores (**Fig. 1b**). The training objective also includes two embedding regularization terms (**Methods**). Spatial adjacencies and sequence-derived peak–motif links encode tissue continuity and potential TF-binding compatibility and guide multi-hop message passing in the shared latent space (**Fig. 1b, c**).

**Fig. 1.**
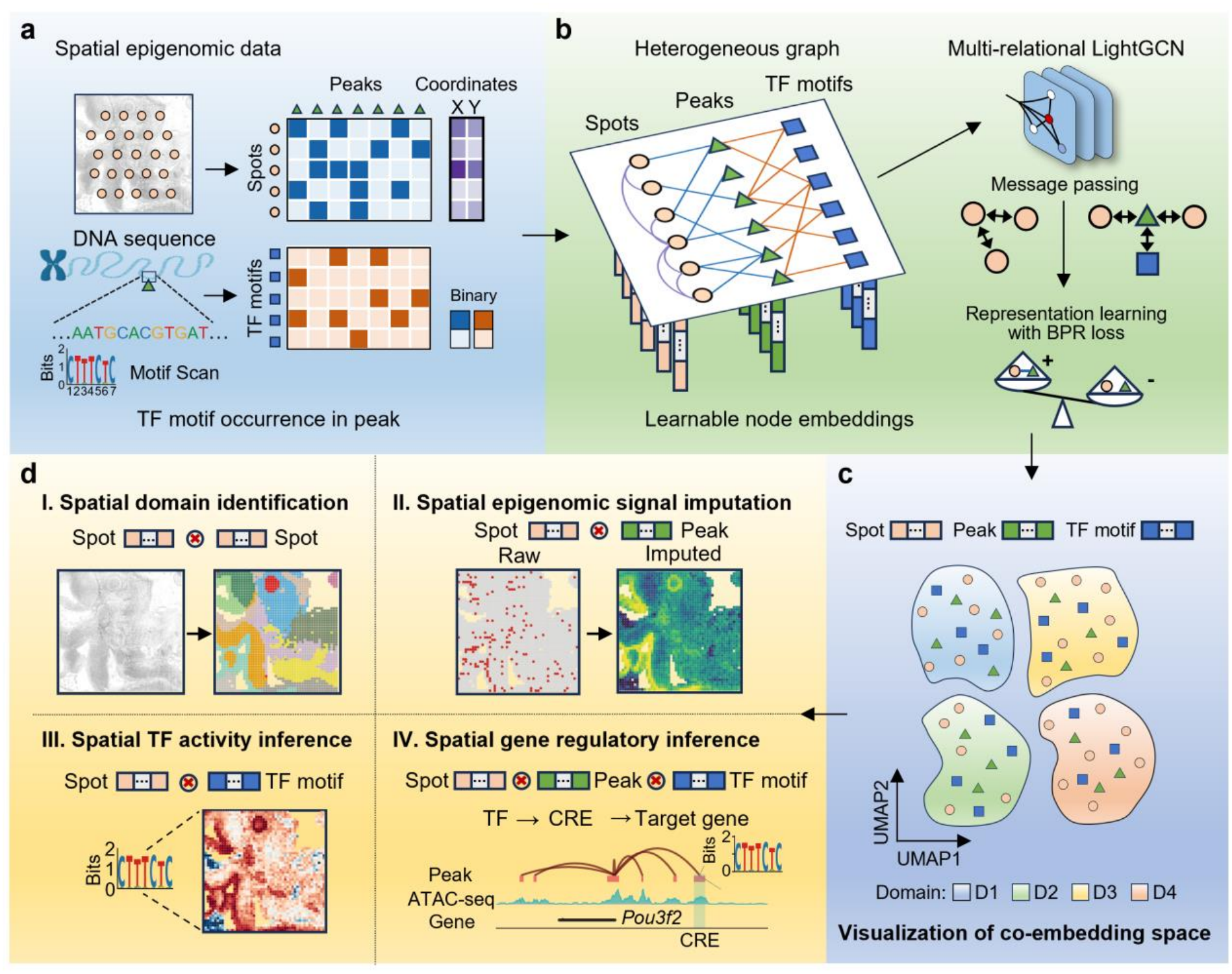
Overview of SEAReg. **a**, Multimodal inputs integrating spatial coordinates, spot–peak chromatin profiles and sequence-derived transcription factor (TF) motif occurrences. **b**, Heterogeneous spot–peak–motif graph construction and joint embedding using a multi-relational LightGCN trained with Bayesian personalized ranking (BPR) loss. **c**, Shared latent space co-embedding of spots (circles), peaks (triangles) and TF motifs (squares) so regulatory features localize near their associated spatial domains. **d**, Four unified downstream applications supported by node similarities: (I) spatial domain identification, (II) spatial epigenomic signal imputation, (III) spatial TF activity inference and (IV) spatial gene regulatory inference prioritizing candidate links between transcription factors, cis-regulatory elements (CREs) and target genes by combining SEAReg associations with paired or external peak–gene links.

In this shared space, pairwise embedding similarities within and across node types support unified analytical tasks (**Fig. 1d**). Spot–spot similarities support spatial domain identification, while spot–feature similarities prioritize domain-enriched peaks and TF motifs. Spot–peak similarities provide continuous association profiles for epigenomic signal imputation. After two-hop propagation through motif-bearing peaks, spot–motif similarities serve as proxies for spatial TF activity. Combining spot, peak and motif embeddings further links spatially localized TF–*cis*-regulatory element (CRE) associations to candidate target genes via paired or external peak–gene evidence. Beyond individual tissue sections, SEAReg also supports joint modeling of multiple sections by coupling section-specific spatial graphs through shared peak nodes, enabling direct comparisons of spatial domains and regulatory patterns across sections.

### SEAReg delineates spatial epigenomic domains and associated regulatory features in the mouse embryo

We applied SEAReg to an E13 mouse embryo spatial ATAC–RNA co-profiling dataset comprising 2,187 spots^3^ (**Fig. 2a**). Clustering of the SEAReg spot embeddings identified 13 spatial domains, visualized by UMAP^13^ and on the tissue section (**Fig. 2b, c**). SEAReg delineated spatial domains aligned with anatomical structures, whereas Descart^5^ produced more fragmented patterns and ArchR^14^ and Signac^15^ showed less distinct separation of forebrain and hindbrain regions (**Fig. 2c**). SEAReg also achieved a higher median Moran’s *I*^16^ than the other methods, indicating greater spatial coherence (**Fig. 2d** and **Source Data Fig. 2**). Matched RNA expression profiles independently corroborated the anatomical identities of SEAReg-identified spatial domains, with D11 corresponding to the eye, D6 and D9 to the hindbrain and forebrain ventricles, and D1 and D7 to hindbrain neurons and the forebrain stratum, respectively (**Fig. 2e** and **Supplementary Fig. 1**).

**Fig. 2.**
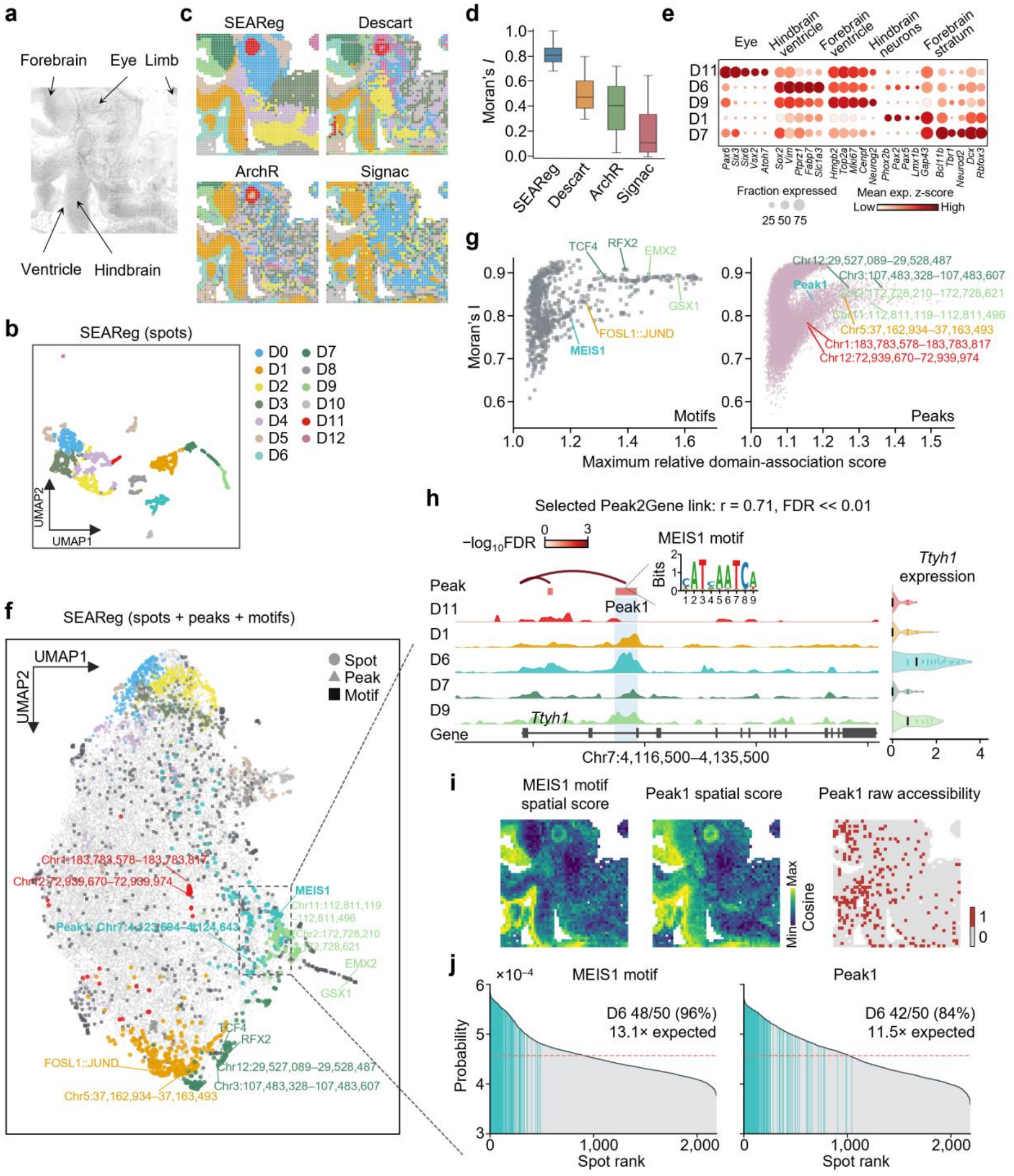
SEAReg identifies spatial epigenomic domains and domain-associated regulatory features in the E13 mouse embryo. **a**, Anatomical reference of the E13 mouse embryo. **b**, Low-dimensional separation of 13 SEAReg spatial domains (D0– D12) on spot UMAP. **c**, Comparison of spatial domain delineation across SEAReg, Descart, ArchR and Signac. **d**, Benchmarking of domain spatial continuity across methods using Moran’s *I* (n=13 domains per method; medians, IQRs and 1.5 × IQR whiskers). **e**, Marker gene expression across five highlighted SEAReg domains (dot size, expressing fraction; color, mean RNA expression z-score). **f**, Joint co-embedding of spots (colored as in **b**), peaks and TF motifs linking representative regulatory features to anatomical domains. Twenty-two peripheral D12 spots lie outside the displayed window. **g**, Spatial coherence (Moran’s *I*) versus domain selectivity (maximum relative domain-association score) across modeled motifs (left) and peaks (right). **h**, Prioritized D6 locus linking Peak1 and MEIS1 to *Ttyh1*, showing regional ATAC tracks, Peak2Gene links and *Ttyh1* RNA violins (black bars, medians). **i**, Signal recovery comparing SEAReg spatial cosine scores for MEIS1 and Peak1 with sparse binary Peak1 accessibility. **j**, Ranked softmax spot-association weights showing D6 assignments for 48 of the top 50 MEIS1 spots and 42 of the top 50 Peak1 spots (dashed line, uniform weight). Source data are provided in **Source Data Fig. 2**.

In the joint embedding, most highlighted peaks and TF motifs were near spots of their corresponding spatial domains (**Fig. 2f**). For example, the EMX2 motif was associated with the forebrain ventricular domain D9, consistent with an established EMX2 role in neocortical area specification^17^. Compared with sparse binary ATAC detections and chromVAR^18^ deviation scores, SEAReg-derived spatial association profiles delineated clearer anatomical patterns for the displayed domain-enriched peaks and motifs (**Supplementary Fig. 2a–e**). These 14 highlighted peaks and motifs achieved strong spatial autocorrelation (Moran’s *I* = 0.776–0.908) together with high domain selectivity (maximum relative domain-association scores = 1.16–1.57; **Fig. 2g; Methods; Source Data Fig. 2)**. To quantitatively evaluate recovery of held-out spot–peak detections, we benchmarked held-out spot–peak link prediction on this E13 section across ten per-spot 80%/10%/10% splits against PeakVI^19^ (**Methods** and **Supplementary Fig. 2f**,**g**). SEAReg outperformed PeakVI in all ten splits, achieving higher mean AUPRC (0.234 versus 0.201) and AUROC (0.727 versus 0.691; two-sided exact paired sign test, Holm-adjusted *P* = 0.00391).

Combining domain-associated features with Peak2Gene links prioritizes compartment-specific *cis*-regulatory relationships. Both the MEIS1 motif and Peak1 (Chr7:4,123,694–4,124,643) were localized near the hindbrain ventricular domain (D6) in the joint UMAP (**Fig. 2f**). Peak1 contained a sequence match to the MEIS1 position weight matrix (PWM) and was linked to the nearby gene *Ttyh1* by ArchR Peak2Gene (P2G) analysis (*r* = 0.71, FDR = 1.22 × 10^−74^; **Fig. 2h**; **Methods**). The linked gene encodes tweety family member 1, a regulator of embryonic neural progenitor maintenance in the ventricular zone^20^. Peak1 chromatin accessibility (1.45 CP10K in D6, 1.31 × the D9 mean) and *Ttyh1* expression were both elevated in D6 (**Fig. 2h** and **Supplementary Fig. 2h–j**). Despite sparse raw Peak1 detections, SEAReg spatial scores sharply delineated D6 for both MEIS1 and Peak1 (**Fig. 2i** and **Supplementary Fig. 2b, d**), placing 48 and 42 D6 spots among the top 50 spots (13.1 × and 11.5 × expected; **Fig. 2j**). Together, these results prioritize a MEIS1-motif-containing candidate regulatory element linked to *Ttyh1* in the hindbrain ventricular zone.

We further applied SEAReg to an independent 50-µm E13 mouse embryo spatial ATAC-seq section comprising 2,275 spots without paired transcriptomic measurements^2^ (**Supplementary Fig. 3a**). SEAReg identified 17 spatial domains and achieved higher domain spatial continuity than Descart, ArchR and Signac (median Moran’s *I* = 0.722 versus 0.398, 0.239 and 0.139; **Supplementary Fig. 3b–d**). The 13 domain-associated features highlighted in the joint UMAP (**Supplementary Fig. 3e**) had spatial Moran’s *I* values of 0.826–0.884 and maximum relative domain-association scores of 1.15–1.58 (**Supplementary Fig. 3f**). In embryonic liver domain D7, the primary site of E13 hematopoiesis, SEAReg prioritized a GATA1::TAL1-motif-containing element, Peak1 (Chr16:49,800,042– 49,800,320), 212 bp upstream of *Cd47*, which encodes a cell-surface protein that protects hematopoietic stem and progenitor cells from macrophage phagocytosis^21^. Peak1 was preferentially detected in D7 (34.5% versus ≤ 5.6% in other domains) alongside elevated ArchR *Cd47* gene scores (median log_2_(GeneScore + 1) = 0.549 versus 0.421–0.440 in the four displayed background domains; **Supplementary Fig. 3g**), and SEAReg spatial scores for both GATA1::TAL1 and Peak1 placed all 50 top-ranked spots (16.4 × expected) in D7 (**Supplementary Fig. 3h, i** and **Supplementary Note 1**). Thus, SEAReg robustly delineates spatial domains and domain-specific regulatory elements with or without paired RNA measurements.

### SEAReg reveals distinct spatial patterns of motif–peak pairs across the ventricular–neuronal interface

In SEAReg’s joint embedding, pairwise cosine similarities define the motif–peak association score (MPAS), peak spatial score (PSS) and motif spatial score (MSS). The motif–peak pair spatial score (MPSS) is the mean of the feature-wise standardized PSS and MSS (**Fig. 3a** and **Methods**). Ranking TF motifs by MPAS across 25,422 peaks showed consistently higher PWM match enrichment among top-ranked motifs than global and degree-matched random backgrounds, indicating that the embeddings retained sequence relationships encoded in the input graph (**Fig. 3b; Source Data Fig. 3**).

**Fig. 3.**
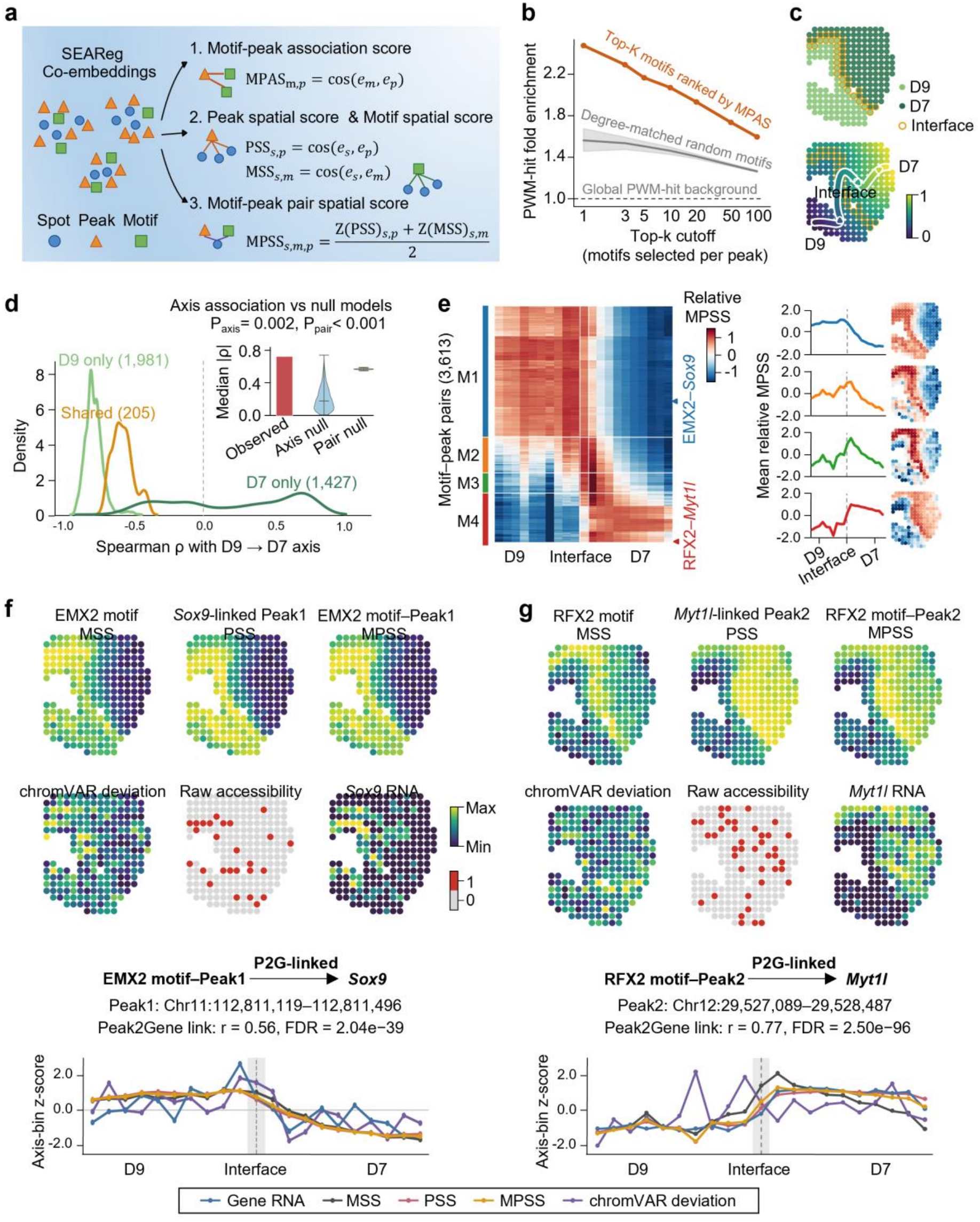
SEAReg reveals distinct spatial patterns of motif–peak pairs across the ventricular–neuronal interface in the E13 mouse embryo. **a**, Definition of four embedding-derived scores—motif–peak association (MPAS), peak spatial (PSS), motif spatial (MSS) and motif–peak pair spatial (MPSS) scores from *L*_2_-normalized spot, peak and motif embeddings (*e*_*s*_, *e*_*p*_ and *e*_*m*_; **Methods). b**, PWM match enrichment among top MPAS-ranked motifs versus 100 motif-degree-matched randomizations (gray band, 95% interval; dashed line, global background). **c**, Construction of the one-dimensional D9-to-D7 spatial coordinate across 226 spots in ventricular D9 and neuronal D7, including 39 boundary-interface spots. **d**, MPSS– coordinate Spearman correlations across candidate pair groups; inset compares observed median |*ρ*| against spatial-axis and matched-pair nulls (1,000 realizations each). **e**, Discovery of four spatial transition modules (M1–M4) by clustering 21-bin-standardized MPSS profiles across 3,613 pairs, displayed as ROI-standardized relative MPSS heatmaps, module mean trajectories (shaded bands, 95% pair-bootstrap CIs) and spatial maps. **f, g**, Representative D9-enriched EMX2–Peak1– *Sox9* (**f**) and D7-enriched RFX2–Peak2–*Myt1l* (**g**) pairs comparing SEAReg spatial scores, chromVAR deviations, measured accessibility, target RNA expression and 21-bin trajectories. Source data are provided in **Source Data Fig. 3** (pair memberships in **Supplementary Data 2**).

We highlighted domain-restricted regulatory elements within individual compartments (**Fig. 2**); however, transcriptional programs frequently shift continuously across adjacent tissue boundaries. We therefore examined the embryonic forebrain ventricular (D9) and neuronal (D7) domains (226 spots), ordered spots along a one-dimensional spatial coordinate across the D9–D7 interface, and divided them into 21 spatial bins to evaluate 3,613 D9/D7-associated motif–peak pairs (**Fig. 3c**; **Methods**). Spearman correlations between MPSS and the spatial coordinate revealed directional spatial patterns (quantified by median |*ρ*|) that were significantly stronger than those observed under spatial-axis and matched-pair null controls (*P*_axis_ = 0.002 and *P*_pair_ < 0.001; **Fig. 3d**). Clustering the 21-bin MPSS profiles identified four modules: D9-enriched M1 (1,983 pairs), D9-to-interface transition M2 (539 pairs), interface-enriched M3 (305 pairs) and D7-enriched M4 (786 pairs; **Fig. 3e and Supplementary Data 2)**. Notably, although both M3 and M4 comprised D7-associated motif–peak pairs, they exhibited distinct spatial patterns and TF motif compositions: M3 peaked immediately on the D7 side of the interface and showed high relative frequencies of homeodomain motifs (such as GSX1, EMX2 and LHX4), extending the homeodomain motif patterns observed in M1–M2 (such as ALX4 and LHX9). In contrast, M4 remained elevated across D7 and showed higher relative frequencies of motifs associated with neuronal development (RFX2 and TCF4)^22,23^. These distinct spatial and regulatory patterns revealed fine-scale regulatory heterogeneity within D7 (**Supplementary Fig. 4a, b**).

Two representative motif–peak pairs illustrated contrasting local patterns along this spatial axis. The EMX2 motif–Peak1 (Chr11:112,811,119–112,811,496) pair in M1 was linked by ArchR Peak2Gene (*r* = 0.56, FDR = 2.04 × 10^−39^) to *Sox9*, a key regulator of neural stem cell maintenance^24^. Its MSS, PSS and MPSS peaked toward D9 and the interface, concordant with regional chromatin tracks and the spatial expression of *Sox9* (**Fig. 3f** and **Supplementary Fig. 4e**). Conversely, the RFX2 motif–Peak2 (Chr12:29,527,089–29,528,487) pair in the D7-enriched module M4 was linked (*r* = 0.77, FDR = 2.50 × 10^−96^) to *Myt1l*, a safeguard of neuronal identity^25^. Its MSS, PSS and MPSS rose across the interface and peaked in early-to-mid D7 bins, matching local chromatin accessibility and *Myt1l* expression (**Fig. 3g** and **Supplementary Fig. 4f**). Across the 21 spatial bins, MPSS profiles tracked target-gene RNA expression more closely (Pearson *r* = 0.684 for *Sox9* and *r* = 0.953 for *Myt1l*) than chromVAR deviation *z*-scores^18^ (*r* = 0.626 and *r* = 0.228, respectively; **Fig. 3f, g** and **Supplementary Fig. 4c, d**). Thus, SEAReg resolves fine-scale spatial transitions of sequence-supported motif–peak pairs across tissue interfaces.

### SEAReg characterizes regional gene regulatory networks across spatial epigenomic modalities in the postnatal mouse brain

We next applied SEAReg to four spatial epigenome–transcriptome datasets from coronal sections of the postnatal (P22) mouse brain, comprising paired ATAC–RNA (9,215 spots), H3K27ac–RNA (9,370 spots), H3K4me3–RNA (9,548 spots) and H3K27me3–RNA (9,752 spots) profiles^3^ (**Fig. 4a, b**). Modeling each section separately, SEAReg identified 13 ATAC, 11 H3K27ac, 10 H3K4me3 and 10 H3K27me3 domains that closely aligned with anatomical structures (**Fig. 4b** and **Supplementary Fig. 6a**). Across the four sections, SEAReg achieved the highest median domain-level Moran’s *I* compared with Descart, ArchR and Signac (**Fig. 4c, Supplementary Fig. 6b** and **Source Data Fig. 4**). Aligning the ATAC and H3K27ac sections on a common grid revealed strong spatial density correspondence between ATAC and H3K27ac domains, particularly in the corpus callosum/oligodendroglia (CC/oligo), lateral ventricle/ventricular zone (LV/VZ) and cortex (**Fig. 4d**; **Supplementary Fig. 5a**; **Methods**). Matched RNA profiles corroborated these pairings through concordant regional expression (**Fig. 4e**; **Supplementary Fig. 5b**), and domain correspondence remained robust to registration perturbations (**Supplementary Fig. 5c**). All three compartments were likewise recovered in the H3K4me3 and H3K27me3 sections with consistent spatial organization (**Supplementary Fig. 6c**).

**Fig. 4.**
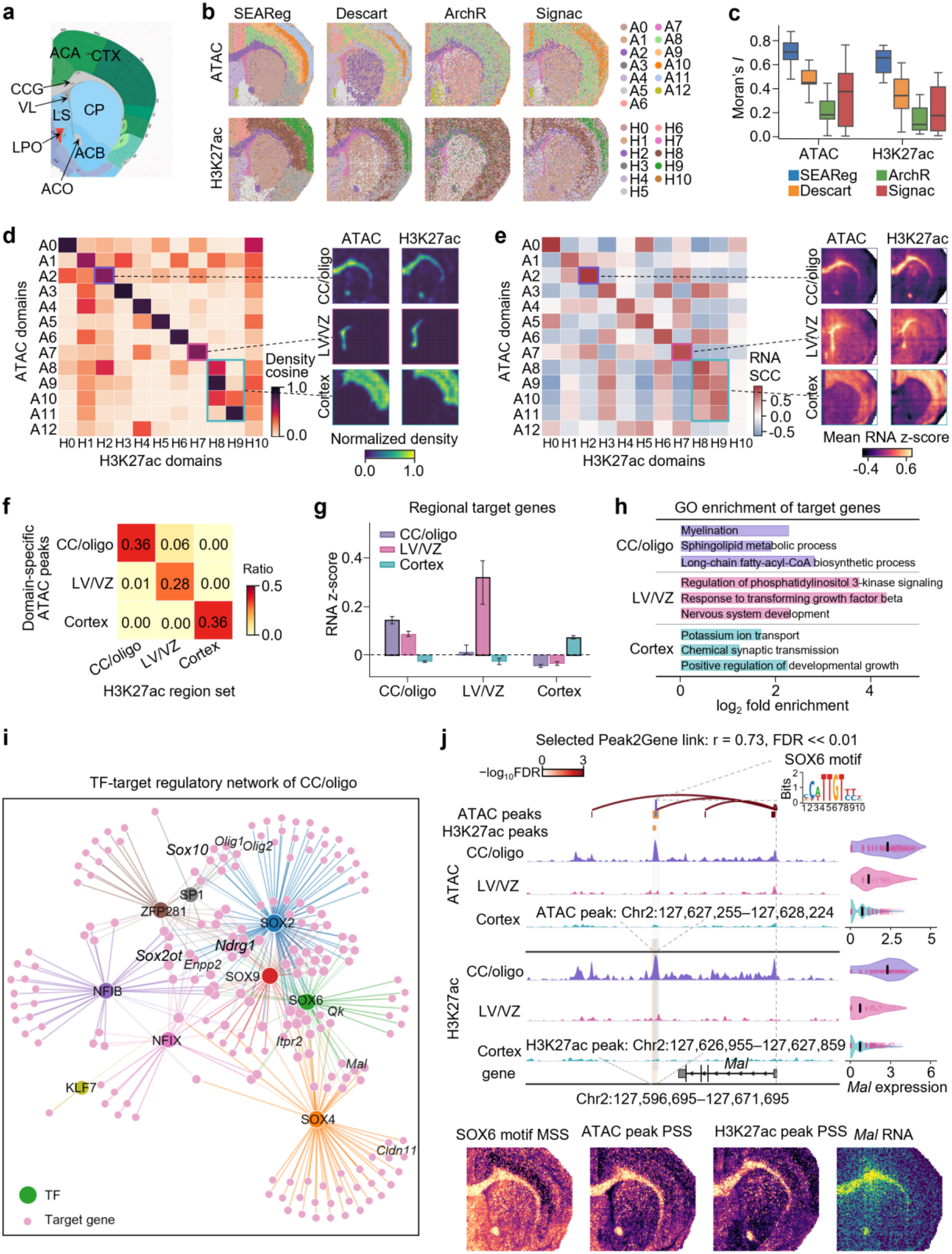
Cross-epigenomic concordance between ATAC and H3K27ac prioritizes domain-specific candidate enhancers and regulatory programs in the P22 mouse brain. **a**, Anatomical reference of the coronal P22 mouse brain. **b**, Spatial domain identification in independent ATAC–RNA and H3K27ac–RNA sections across four methods. **c**, Comparison of domain spatial continuity across methods using Moran’s *I* (n=13 ATAC and 11 H3K27ac domains per method; medians, IQRs and 1.5 × IQR whiskers). **d, e**, Cross-section domain alignment by spatial density cosine similarity (**d**) and Spearman correlations of domain-minus-outside RNA expression vectors across highly variable genes (**e**), highlighting corpus callosum/oligodendroglia (CC/oligo), lateral ventricle/ventricular zone (LV/VZ) and cortex. **f**, Fractions of distal ATAC candidates with qualifying overlap with H3K27ac candidates in matched and mismatched regions. **g**, Two-section mean regional RNA z-scores of H3K27ac-supported enhancer targets (n=577, 60 and 720 genes for CC/oligo, LV/VZ and cortex, respectively). Bars show medians with 95% gene-bootstrap CIs. One-sided gene-paired Wilcoxon tests were BH-adjusted across six contrasts (all *q* ≤ 1.19 × 10^−7^; **Source Data Fig. 4). h**, GO enrichment of prioritized target genes (log_2_ fold enrichment from one-sided hypergeometric tests, with BH correction across 6,351 tests). **i**, Inferred CC/oligo TF–target regulatory network (353 edges; large nodes, TFs; small nodes, targets). **j**, Representative SOX6–enhancer– *Mal* locus showing regional ATAC/H3K27ac tracks, Peak2Gene linkage, motif match, *Mal* RNA violins, raw motif and peak spatial score maps and an RNA expression map. Source data are provided in **Source Data Fig. 4** (gene-level tables in **Supplementary Data 3**).

Using SEAReg spot and peak embeddings, we identified distal ATAC and H3K27ac peaks specific to CC/oligo, LV/VZ or cortex. Because chromatin accessibility alone cannot distinguish active enhancers from poised enhancers and other regulatory elements, we used H3K27ac, a hallmark of active enhancers^26^, to prioritize candidate enhancers. Region-matched overlap identified 1,117 of 3,062 candidates in CC/oligo (36.5%), 155 of 552 in LV/VZ (28.1%) and 1,808 of 4,955 in cortex (36.5%), substantially exceeding the overlap observed between mismatched regions (0–6.3%; **Fig. 4f**). Consistently, distal accessible sites overlapping measured H3K27ac peaks exhibited stronger H3K27ac signals in their regions of origin (**Supplementary Fig. 5d**). ArchR P2G analysis linked the prioritized enhancers to 589, 61 and 728 candidate target genes in CC/oligo, LV/VZ and cortex, respectively. Among these, 577, 60 and 720 genes had measurable RNA expression in both ATAC–RNA and H3K27ac–RNA sections. Each target set showed preferential expression in its region of origin across both sections (**Fig. 4g; Supplementary Fig. 5e**). This regional preference extended to the H3K4me3–RNA and H3K27me3–RNA sections, where mean RNA z-scores were likewise highest in the corresponding regions (**Supplementary Fig. 6d**). Compared with matched background genes, higher proportions of targets exhibited elevated promoter H3K4me3 (54.4–78.9% versus 39.4–58.3%) and reduced gene-body H3K27me3 (60.8–80.4% versus 38.8– 66.0%) in their regions of origin relative to the other two regions pooled (**Supplementary Fig. 6e, f**). Gene Ontology (GO)^27,28^ enrichment analysis of the annotated targets (441, 46 and 532 genes, respectively; **Methods**) revealed distinct regional functions. CC/oligo targets were enriched for myelination and lipid metabolism, LV/VZ targets for developmental signaling and nervous system development, and cortical targets for potassium ion transport and synaptic transmission (**Fig. 4h; Supplementary Data 3**).

Across the 8,569 region–peak entries (8,388 unique distal ATAC peaks), H3K27ac-supported peaks showed higher P2G linkage rates than unsupported peaks in CC/oligo (48.9% versus 39.9%, *P* = 9.72 × 10^−7^) and cortex (38.4% versus 33.5%, *P* = 2.76 × 10^−4^), with a consistent trend in LV/VZ (37.4% versus 32.5%, *P* = 0.159; 42.1% versus 35.7% across pooled region–peak entries; **Supplementary Fig. 5f**), as well as stronger maximum P2G correlations among linked peaks in CC/oligo (median *r* = 0.365 versus 0.300, *P* = 8.61 × 10^−18^) and cortex (0.355 versus 0.320, *P* = 1.68 × 10^−6^; LV/VZ, 0.303 versus 0.288, *P* = 0.585; pooled linked entries, 0.357 versus 0.309). Moreover, genes linked exclusively to H3K27ac-unsupported peaks showed no significant enrichment for any of the nine displayed region-specific GO terms (0/9 at *q* < 0.05; **Supplementary Fig. 5f** and **Supplementary Data 3**).

Next, we identified region-specific TF motifs from SEAReg spot–motif associations and linked them to the H3K27ac-supported candidate enhancers via DNA sequence matches, requiring concordant regional RNA enrichment for both the corresponding TF genes and enhancer-linked target genes (**Methods**). Assembling the resulting TF–enhancer–target triplets yielded regional regulatory networks (**Supplementary Fig. 5g**; **Supplementary Data 3**). The CC/oligo network comprised 375 triplets (353 distinct TF–target edges) connecting nine TFs, 168 candidate enhancers and 194 target genes (**Fig. 4i**), prominently featuring SOX-family TFs (SOX2, SOX4, SOX6 and SOX9; with SOX6 and SOX9 established regulators of oligodendrocyte maturation and glial specification^29,30^). Linked targets included *Sox10*, a master regulator of oligodendrocyte differentiation^31^, as well as *Cldn11* and the myelin-associated gene *Mal*, which mediates axon–glia maintenance in the central nervous system^32^. At the *Mal* locus, a distal ATAC peak (Chr2:127,627,255–127,628,224) containing a SOX6 motif overlapped a CC/oligo H3K27ac peak (Chr2:127,626,955–127,627,859) and was linked to *Mal* (*r* = 0.73, FDR = 4.46 × 10^−78^), with concordant CC/oligo enrichment of SOX6 MSS, ATAC/H3K27ac peak PSS and *Mal* RNA (**Fig. 4j**). Similarly, the LV/VZ and cortical networks encompassed 55 and 360 distinct TF–target edges linking 10 and 6 TFs to 23 and 204 target genes, respectively, including neural progenitor- and neuron-associated targets such as *Ascl1, Msi1, Kcnma1* and *Cplx1*, further illustrated by representative NFIB–enhancer–*Rmst* and NEUROD1–enhancer–*Cacnb4* loci (**Supplementary Fig. 7a–d**). Across the four P22 sections, Mal, Rmst and Cacnb4 showed region-associated ATAC and H3K27ac signals at their linked distal regulatory elements, along with distinct promoter and gene-body chromatin states. Mal in CC/oligo and Rmst in LV/VZ exhibited the highest promoter H3K4me3, lowest gene-body H3K27me3 and highest RNA expression in their respective regions. Cacnb4 showed elevated promoter H3K4me3 in both LV/VZ and cortex, but the lowest gene-body H3K27me3 and highest RNA expression in cortex (**Supplementary Fig. 6g–i**).

### SEAReg links spatial peak and motif modules to B-cell states and receptor gene activity in human tonsil

We applied SEAReg to a human tonsil spatial ATAC-seq dataset comprising 2,488 spots at 20-µm resolution^2^. SEAReg identified three spatial domains, with D2 overlapping histologically annotated germinal centers (GCs) (**Fig. 5a**). Clustering the SEAReg-derived spatial profiles of 17,630 spatially informative peaks identified two peak modules, PM1 (12,501 peaks) and PM2 (5,129 peaks; **Methods** and **Supplementary Data 4**). The two modules showed complementary spatial patterns, with PM1 predominantly associated with regions outside GCs and PM2 with GC-rich regions (**Fig. 5b**). Across GC boundaries, PM dominance shifted from PM1 outside GCs to PM2 inside GCs (**Fig. 5c**).

**Fig. 5.**
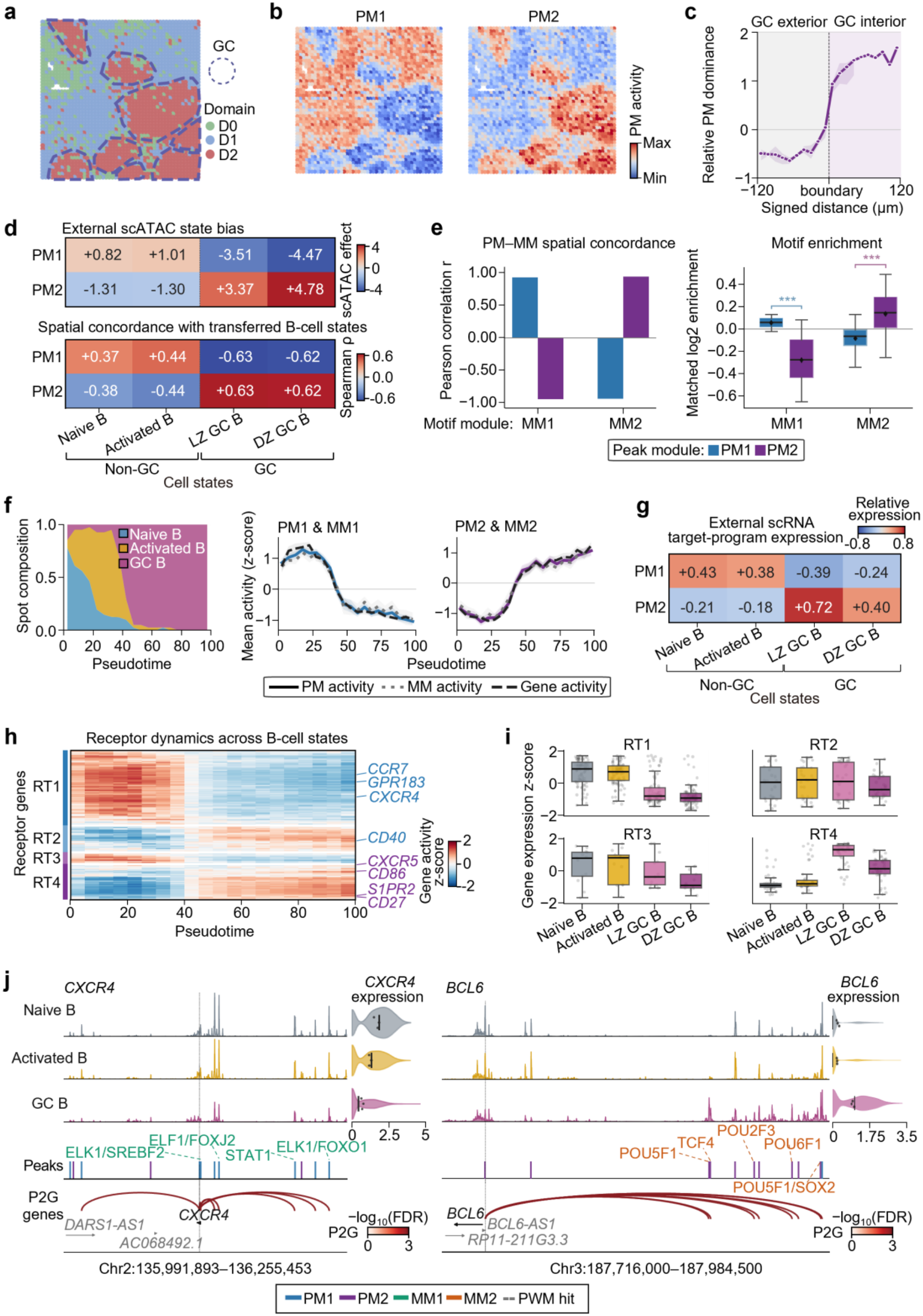
SEAReg identifies spatially coordinated peak and motif modules across GC and non-GC regions in the human tonsil. **a**, Spatial domain delineation in the human tonsil (2,488 spots; dashed outlines, germinal centers, GCs). **b**, Spatial organization of non-GC (PM1) and GC-enriched (PM2) peak modules (display clipped to ±2.5). **c**, Relative PM2-over-PM1 dominance across signed distance from D2 GC borders (computed from unclipped module activities; shading, range of regional means where at least two GCs contributed). **d**, Anchoring of peak modules to B-cell states by external scATAC-seq state-versus-rest accessibility contrasts (top, donor means in percentage points) and transferred scRNA-seq state correlations (bottom, Spearman *ρ*; two-sided toroidal-shift tests, BH-adjusted *q* = 4.0 × 10^−4^ for all four highlighted states; **Supplementary Data 4). e**, Spatial Pearson correlation (left; toroidal-shift test, *P* = 0.001 for all four pairs) and matched log_2_ PWM enrichment between PM1/PM2 and MM1/MM2 (right; two-sided paired *t*-tests, \*\*\**P* = 5.87 × 10^−51^ for MM1 and \*\*\**P* = 1.09 × 10^−21^ for MM2). **f**, Regulatory dynamics along B-cell pseudotime (818 spots), tracking cell-state proportions, PM/MM activity and target ATAC GeneScores (shading, 95% spot-bootstrap CIs). **g**, Background-corrected external scRNA-seq target-program scores for PM1 and PM2 across four B-cell states (means across three donors). **h, i**, Classification of 166 receptor-associated genes into four pseudotime trajectories (RT1–RT4; n=82, 29, 13 and 42; **h**) and comparison of within-gene expression z-scores across four B-cell states in external scRNA-seq (i; medians, IQRs and 1.5 × IQR whiskers; gene-block Friedman tests, BH-adjusted *q* = 2.69 × 10^−19^ for RT1 and 1.11 × 10^−13^ for RT4; **Source Data Fig. 5). j**, Representative *CXCR4* (PM1-linked) and *BCL6* (PM2-linked) loci illustrating module-specific chromatin accessibility, window-wide PM1/PM2 peak ticks, external scRNA-seq expression violins (points, donor means; pooled GC includes cycling GC), PWM hits and P2G links. Source data are provided in **Source Data Fig. 5** (full comparisons in **Supplementary Data 4**).

Germinal center responses involve coordinated changes in B-cell states and their spatial organization. To relate these spatial patterns to B-cell states, we examined peak accessibility in an external single-cell ATAC-seq (scATAC-seq) reference from seven donors^33^. Donor-averaged accessibility contrasts for each state relative to the remaining reference states were positive for PM1 in naive and activated/pre-GC B cells and for PM2 in light-zone (LZ) and dark-zone (DZ) GC B cells (**Fig. 5d** and **Supplementary Fig. 8a**). Across tissue spots, PM1 activity correlated positively with naive and activated/pre-GC B-cell state scores transferred from the single-cell RNA-seq (scRNA-seq) reference^33^ (Spearman *ρ* = 0.37–0.44) and negatively with LZ and DZ GC B-cell states (*ρ* = −0.63 to −0.62), whereas PM2 showed the opposite pattern for these four states (*ρ* = 0.62–0.63 for GC and −0.44 to −0.38 for non-GC states; **Fig. 5d**). Clustering the spatial profiles of 585 TF motifs selected using the same spatial criteria identified two motif modules, MM1 (270 motifs) and MM2 (315 motifs; **Supplementary Fig. 8b**). MM1 and MM2 closely tracked PM1 and PM2, respectively, across spots (Pearson *r* = 0.935 and 0.946), and peaks in PM1 and PM2 were selectively enriched for PWM sequence matches to motifs in MM1 and MM2, respectively (**Fig. 5e** and **Supplementary Data 4**).

We next ordered 818 B-cell-lineage spatial ATAC-seq spots along a pseudotime axis anchored by naive, activated/pre-GC and GC B-cell states from the scRNA-seq reference^33^ (**Fig. 5f** and **Methods**). Using published P2G links^33^, we assigned candidate target genes to their dominant peak module, yielding 1,981 PM1-linked and 1,204 PM2-linked targets (**Methods**). Toward the GC end of the axis, PM1/MM1 activity and PM1-target ATAC GeneScores declined, whereas PM2/MM2 activity and PM2-target GeneScores increased (**Fig. 5f**). Across the 1,898 PM1 and 1,163 PM2 targets evaluable in external scRNA-seq across all three donors, background-corrected expression of PM1 targets was lower in GC than in non-GC B cells, whereas PM2 target expression was higher (**Fig. 5g** and **Supplementary Fig. 8c**).

Among P2G-linked targets, 166 receptor-associated genes met the OmniPath^34^ annotation and external multi-omic support criteria, including 111 genes assigned to PM1 and 55 to PM2 (**Methods** and **Supplementary Data 4**). Within each peak module, clustering the receptor GeneScore trajectories identified two groups with opposing trends (receptor trajectories RT1–RT4; **Fig. 5h**). Across the 818 spots, 122 of the 166 receptor-associated genes (73.5%) followed their dominant peak module, correlating negatively with pseudotime for 80 of 82 PM1-linked RT1 genes and positively for all 42 PM2-linked RT4 genes. The other 44 genes showed the opposite direction, including two weakly positive RT1 genes, 29 PM1-linked RT2 genes (including *CD40*) and 13 PM2-linked RT3 genes (**Supplementary Fig. 8d** and **Supplementary Data 4**). In external scRNA-seq data, RT1 genes (n = 82) showed higher expression in non-GC B-cell states and RT4 genes (n = 42) in GC B-cell states (**Fig. 5i** and **Source Data Fig. 5**). RT1 included the B-cell positioning receptors *CCR7*^35^ and *GPR183*^36^, whereas RT4 included *S1PR2*, which contributes to GC confinement^37^.

Representative loci illustrated candidate *cis*-regulatory differences between non-GC and GC compartments. The low-affinity IgE receptor *FCER2* (CD23; PM1/RT1)^38^ was linked exclusively to five PM1 peaks (**Supplementary Fig. 8e**). Similarly, at the chemokine receptor *CXCR4* (PM1/RT1), all eight linked candidate peaks belonged to PM1 and seven contained MM1 motif matches (**Fig. 5j**). CXCR4 also has a role in dark-zone positioning within GCs^39,40^. Conversely, at the GC-confinement receptor *S1PR2* (PM2/RT4)^37^, two PM2 peaks contributed 78.2% of the P2G weight (led by *r* = 0.902) against one PM1 peak (**Supplementary Fig. 8** and **Supplementary Data 4**). At the transcriptional repressor BCL6 (PM2), required for GC formation^41^, seven of eight linked peaks belonged to PM2 and all seven contained MM2 motifs (**Fig. 5j**). In external scRNA-seq data, pooled GC B cells showed lower expression of *FCER2* and *CXCR4* and markedly higher expression of *S1PR2* and *BCL6* than non-GC B cells (**Fig. 5j, Supplementary Fig. 8e** and **Supplementary Data 4**), underscoring SEAReg’s ability to link multi-peak, motif-coupled candidate regulatory programs to target-gene expression patterns.

### SEAReg resolves spatiotemporal patterns of pallium-associated regulatory elements during embryonic brain development

We next applied SEAReg to a four-stage mouse embryonic brain spatial ATAC–RNA co-profiling (MISAR-seq) dataset spanning E11.0, E13.5, E15.5 and E18.5 (7,118 spots)^22^. We constructed a motif-free spot–peak graph over 120,380 shared peaks— omitting global motif hubs to limit cross-stage mixing—paired with boundary-preserving adaptive depth gating (**Methods** and **Supplementary Note 2**). Using this formulation, SEAReg identified 16 spatial domains that tracked major forebrain (pallium, subpallium and thalamus), hindbrain and non-neural structures across development, with D7 associated with the pallial primordium at E11.0 and the ventricular zone of the dorsal pallium (DPallv) at E13.5–E18.5, and D6 associated with the mantle zone of the dorsal pallium (DPallm) from E13.5 onward (**Fig. 6a**). Across 7,037 anatomically annotated spots, SEAReg outperformed seven spatial and single-cell integration methods (Signac LSI^15^, Harmony^42^, SCALEX^43^, PeakVI^19^, STAligner^44^, GraphST^45^ and INSTINCT^6^) on pooled clustering agreement (ARI = 0.288, NMI = 0.496, AMI = 0.492 and FMI = 0.375), developmental structure fidelity (0.654; averaging cross-stage shared-structure transfer *F*_1_ = 0.542 and single-stage structure recovery *F*_1_ = 0.766) and within-stage structure preservation (0.609; **Fig. 6b, Supplementary Fig. 9, Supplementary Table 3** and **Supplementary Data 5**).

**Fig. 6.**
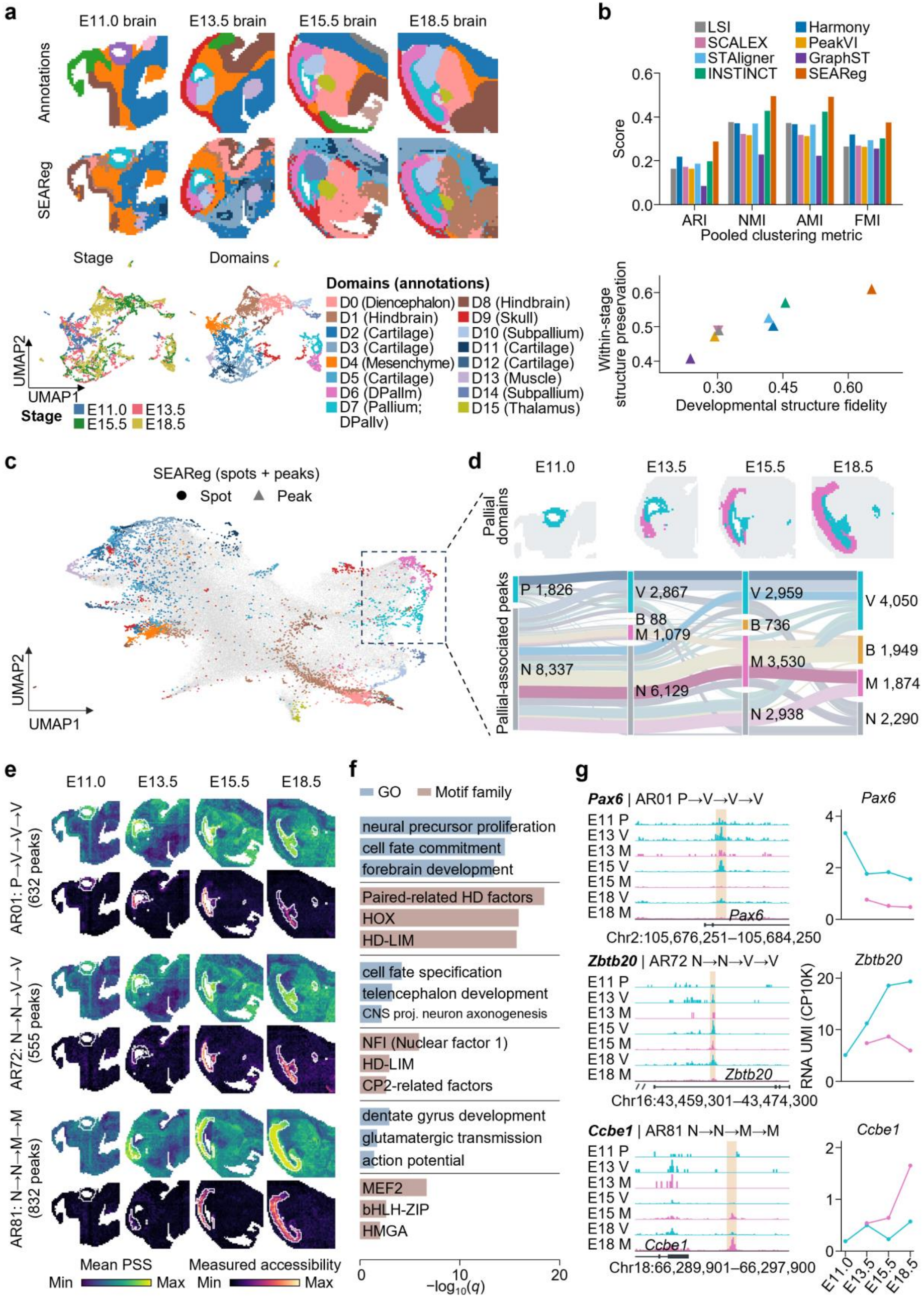
SEAReg resolves spatiotemporal patterns of pallium-associated regulatory elements during embryonic brain development. **a**, Cross-stage spatial domain tracking across E11.0, E13.5, E15.5 and E18.5 (7,118 spots), showing reference anatomy, SEAReg domains (*K* = 16) and spot UMAPs colored by stage or domain. **b**, Multi-stage integration benchmarking across eight methods on pooled clustering agreement (top; 7,037 annotated spots) and within-stage preservation versus developmental structure fidelity (bottom; **Supplementary Table 3). c**, Joint co-embedding of 7,118 spots and 120,380 shared peaks across stages (gray triangles; dashed box, pallial region). **d**, Classification of 10,163 pallial peaks into 85 four-stage accessibility trajectories across seven pallial target groups (P, E11.0 D7; V, E13.5–E18.5 D7; M, E13.5–E18.5 D6; B, both; N, neither). **e**, Whole-section maps of mean PSS and mean measured ATAC accessibility (log1p(CP10K)) for focal trajectories AR01, AR72 and AR81. Each trajectory and metric shares its color scale across stages. White contours outline target domains. **f**, P2G target GO enrichment (one-sided hypergeometric, BH-adjusted) and covariate-adjusted motif-family enrichment (one-sided Rao score, BH-adjusted) for focal trajectories. Both sets of bars show negative base-10 logarithms of adjusted P values. **g**, Representative *Pax6* (AR01), *Zbtb20* (AR72) and *Ccbe1* (AR81) loci showing stage-resolved ATAC tracks (in-peak endpoint CPM, with focal peaks shaded) and regional pooled RNA (CP10K) across P/V (cyan) and M (magenta). Source data are provided in **Source Data Fig. 6** and **Supplementary Data 5**.

The joint embedding placed 7,118 spots and 120,380 shared peaks in a common space (**Fig. 6c**). Among the 7,118 spots with paired ATAC and RNA measurements, 818 belonged to seven pallial groups comprising the E11.0 pallium (P) and the ventricular (V) and mantle (M) zones at each of the three later stages. Median in-peak fragments per spot rose approximately five- to sixfold between E13.5 and E15.5 (from 4,585 to 22,837 in V and 3,352 to 21,651 in M; **Supplementary Fig. 10a**). We applied adaptive depth gating to mitigate depth-related shifts in first-layer messages (**Supplementary Note 2**). Combining learned embedding affinity to pallial domains (D7/D6 versus non-pallial domains) with depth-normalized regional accessibility (mean log1p(CP10K); **Methods**) classified 10,163 pallium-associated peaks into 85 four-stage accessibility trajectories (AR01–AR85, encoding support as P, V, M, both zones [B] or neither [N]). The 44 trajectories with at least 10 peaks accounted for 10,034 peaks (98.7%; **Fig. 6d, Supplementary Fig. 10a** and **Supplementary Data 5**).

Three focal trajectories illustrated distinct spatiotemporal programs across the developing pallium. The persistent ventricular (P→V→V→V; AR01, 632 peaks) and late ventricular (N→N→V→V; AR72, 555 peaks) trajectories both met regional support criteria in V at E15.5–E18.5, with AR01 supported from E11.0 and AR72 first reaching regional support at E15.5. Their within-stage mean PSS maps correlated strongly across paired spots (Spearman *ρ* = 0.949–0.974), whereas stage-resolved measured accessibility separated when regional support was first reached. In contrast, the late mantle trajectory (N→N→M→M; AR81, 832 peaks) emerged at E15.5 in the differentiating mantle zone. At that stage, measured accessibility for AR72 averaged 0.084 in V and 0.035 in M, compared with 0.014 in V and 0.078 in M for AR81 (mean log1p(CP10K); **Fig. 6e**). Across 174 non-overlapping forebrain spatial patches, covariate-adjusted spatial-patch peak–gene partial correlations supported 1,618 of 33,285 tested peak–gene pairs, linking 1,441 of the 10,163 pallial study peaks to 877 target genes (**Methods**). Enriched GO terms among linked genes included neural precursor cell proliferation for AR01, telencephalon development for AR72 and glutamatergic synaptic transmission for AR81 (**Fig. 6f** and **Supplementary Fig. 10b**). Sequence-covariate-adjusted motif tests identified strong enrichment of homeodomain families in AR01 (*Z* = +8.6 to +9.5, *q* < 0.05), NFI motifs among AR72 peaks (*Z* = +5.3, *q* < 0.05; versus *Z* = −5.9 in AR01) and MEF2 motifs in AR81 (*Z* = +5.7, *q* < 0.05; **Fig. 6f** and **Supplementary Fig. 10c**).

Genomic accessibility tracks, regional RNA profiles and single-peak spatial maps corroborated these trajectory-specific programs at representative loci (**Fig. 6g** and **Supplementary Fig. 10d–f**). In AR01, a promoter-proximal element (Chr2:105,680,442–105,680,971; 839 bp from the *Pax6* TSS) linked to *Pax6* (*r*_patch_ = 0.57, *q*_pos_ = 2.15 × 10^−13^) remained accessible from E11.0 P through E18.5 V alongside sustained V-over-M *Pax6* expression, consistent with PAX6 function in dorsal cortical progenitors^46^. In AR72, a distal peak 36.8 kb upstream of the *Zbtb20* TSS (Chr16:43,466,581–43,467,099; *r*_patch_ = 0.31, *q*_pos_ = 1.26 × 10^−3^) gained V support at E15.5–E18.5 alongside elevated V-over-M expression (18.6 and 19.3 CP10K; 2.15× and 3.23× M) of *Zbtb20*, which promotes late neocortical astrocytogenesis^47^. Conversely, in AR81, a peak overlapping the ±2-kb promoter window and centered 2.2 kb from the *Ccbe1* TSS (Chr18:66,294,655–66,295,155; *r*_patch_ = 0.59, *q*_pos_ = 2.79 × 10^−14^) gained M support at E15.5–E18.5 alongside elevated M-over-V *Ccbe1* expression (0.64 and 1.65 CP10K; 2.79× and 2.91× V; **Fig. 6g, Supplementary Fig. 10d–f** and **Supplementary Data 5**).

Among the 877 P2G-linked target genes, 284 were linked to multiple peaks, of which 256 (90.1%) had peaks assigned to different four-stage trajectories (multi-path genes; **Supplementary Fig. 11a**). Across 174 forebrain patches, models using all linked peaks for these multi-path genes achieved a median in-sample RNA *R*^2^ of 0.156, improving in-sample fit over each gene’s best single peak (0.116, as expected when adding predictors; *P* = 9.6 × 10^−44^), peak-count-matched random sets (0.061; *P* = 2.3 × 10^−43^) and single-peak target genes (*n* = 593; median *R*^2^ = 0.060, *P* = 1.1 × 10^−98^). Multi-path genes were also enriched across the displayed neurodevelopmental and transcriptional-regulation GO terms compared with single-peak genes (nominal one-sided Fisher’s exact tests, odds ratios = 1.9–3.0, *P* < 0.01; **Supplementary Fig. 11b**). Representative loci illustrated temporal and regional divergence among co-targeting peaks: at the regulator of neuronal differentiation *Mef2c*^48^, Peak1 (AR65, N→M→M→B) gained M support at E13.5 whereas Peak2 (AR80, N→N→M→B) emerged at E15.5 before both expanded to B at E18.5 (**Supplementary Fig. 11c**,**d**); at the callosal projection neuron determinant *Satb2*^49^, Peak3 (AR79, N→N→M→V) and Peak4 (AR80, N→N→M→B) both showed M support at E15.5 before diverging to V-only versus B support at E18.5 (**Supplementary Fig. 11e**,**f**). Together, these results demonstrate SEAReg’s ability to integrate multi-stage spatial ATAC-seq data and identify multiple candidate *cis*-regulatory elements linked to the same gene with distinct accessibility trajectories.

## Conclusion and Discussion

SEAReg establishes a unified heterogeneous graph representation-learning framework to decode multi-scale chromatin regulation from spatial epigenomics data in diverse tissues, modalities and developmental stages. Unlike spot-centric spatial clustering or batch-alignment approaches, SEAReg propagates information across spatial, spot–peak and peak–motif relations to co-embed spots, peaks and motifs in a shared space, overcoming extreme data sparsity while preserving peak-level regulatory identity. Across diverse biological systems, SEAReg resolves regulatory organization beyond domain-level or single-modality analyses: continuous sub-domain motif–peak gradients across the embryonic forebrain ventricular–neuronal interface; cross-modality ATAC and H3K27ac concordance that refines open chromatin into H3K27ac- and transcriptionally supported regional candidate enhancers in the mouse brain; spatially coordinated germinal center programs and niche-sensing receptor transitions in human tonsil without paired spatial RNA; and multi-stage developmental integration with boundary-preserving depth gating, revealing that 256 of 284 multi-peak pallial target genes are linked to candidate *cis*-regulatory elements with divergent accessibility trajectories.

Extending SEAReg along the molecular regulatory axis highlights clear opportunities to broaden its graph formulation. First, at the chromatin layer, SEAReg currently encodes spot–peak edges as binary detections under a ranking objective to resist extreme sparsity in ATAC-seq and narrow-peak H3K27ac profiles; incorporating quantitative edge weights and jointly embedding registered multi-omic chromatin layers could distinguish poised, primed and active enhancer states as well as broad repressive domains marked by H3K27me3 or H3K9me3. Second, because genes are not yet explicit graph nodes, target linkage currently relies on post-hoc peak–gene correlations. Adding explicit gene nodes from paired spatial multi-omic expression alongside spatially resolved chromatin-contact edges from emerging spatial Hi-C technologies^50–52^ would provide direct physical proximity evidence toward single-spot regulatory inference. Third, because peak–motif edges reflect sequence compatibility rather than direct occupancy, our downstream analyses pair SEAReg embeddings with expression, active marks and peak–gene support to help prioritize candidate TFs among paralogs with similar motifs, whereas causal validation requires binding and perturbation assays.

Complementary extensions govern tissue modeling at spatial and temporal scales. At current 20–50-µm resolutions, individual spots sample mixtures of cell states, so reference-anchored pseudotimes and cross-stage accessibility trajectories capture spatiotemporal state correspondence rather than clonal lineage; incorporating cell-type deconvolution priors will further resolve this cellular heterogeneity. Temporally, our four-stage brain model omitted motif nodes to limit cross-stage mixing across globally connected motif hubs, making stage-modulated motif propagation a natural next step for tracking developmental *trans*-regulator switching. Spatially, SEAReg could be extended to consecutive sections by connecting spots across tissue planes, as demonstrated for three-dimensional domain reconstruction in spatial transcriptomics^53^. In addition, mini-batch and inductive subgraph-sampling extensions would enable mapping new tissue sections onto large-scale reference atlases without fully joint retraining.

As spatial epigenomic, chromatin-conformation and multi-omic technologies advance toward single-cell resolution and larger cohorts, scalable frameworks uniting tissue architecture with *cis*- and *trans*-regulatory logic will become increasingly essential. SEAReg provides an adaptable computational foundation for decoding spatially resolved chromatin regulation across development, immunity and disease.

## Methods

### Data preprocessing

#### Single-section spatial epigenomics

For each section, retained peak counts were represented by a matrix 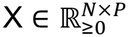, where *N* and *P* denote the numbers of spots and peaks, respectively. The binary spot–peak incidence matrix *B* was defined by *B*_*ip*_ = 1(*X*_*ip*_ > 0), indicating whether peak *p* was detected in spot *i*. Motif scanning was performed on peak sequences using motifmatchr^54^ with JASPAR 2024 CORE vertebrate motifs^55^ to obtain the binary peak–motif matrix *H* ∈ {0,1}^*P*×*M*^.

#### Multi-section spatial epigenomics

Section-specific peaks were merged into a shared peak set and recounted across sections using Signac FeatureMatrix^15^ to obtain the unified spot–peak count matrix *X* and binary incidence matrix *B*, without motif nodes (**Supplementary Table 1**).

### Heterogeneous graph construction and degree-ratio normalization

Spot–peak and peak–motif edges were constructed from the binary matrices B and H, respectively, and spatial edges were defined using spot coordinates within each section. Each relation’s square adjacency matrix A was symmetrically normalized as

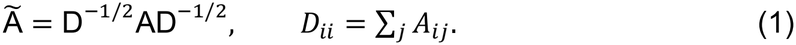

The normalized spot–peak block *G* (*N* × *P*) and peak–motif block *H*_*n*_ (*P* × *M*) denote the normalized bipartite blocks, and *W* (*N* × *N*) denotes the normalized within-section spatial adjacency connecting spot pairs within *k* times the minimum nonzero nearest-neighbor distance without self-loops (*k* = 3 for P22 brain; *k* = 4 for the E13, tonsil and developmental sections, **Supplementary Table 2**). We floored degrees at *ε* = 10^−8^ for symmetric normalization.

The contributions of spatial and motif residual terms were scaled according to degree ratios in the binary graphs:

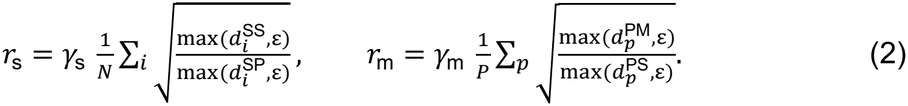

Here, 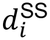 and 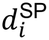 denote the spatial and spot–peak degrees of spot *i*, while 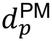 and 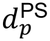 denote the peak–motif and peak–spot degrees of peak *p*. The parameters *γ*_s_ and *γ*_m_ weight the spatial and motif residual terms (*ε* = 10^−8^, **Supplementary Table 2**). In joint training, the spatial degree-ratio average was computed separately for each section.

### SEAReg embedding model, objective and optimization

Trainable *d*-dimensional embeddings for all spots, peaks and motifs, denoted by S^(0)^ ∈ ℝ^*N*×*d*^, P^(0)^ ∈ ℝ^*P*×*d*^ and M^(0)^ ∈ ℝ^*M*×*d*^, were initialized using Xavier uniform initialization. SEAReg used two LightGCN-style propagation layers^11^ with an embedding dimension of *d* = 64. Embeddings were updated at layer *l* as:

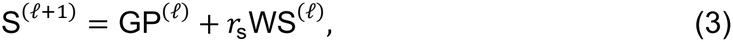

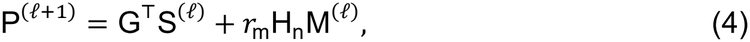

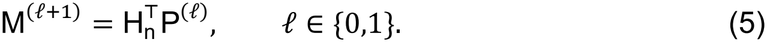

Equations (3)–(5) describe motif-informed single-section models; the multi-section developmental model omitted the motif branch and applied first-layer adaptive depth gating. The final embeddings of spots, peaks and motifs were obtained by summing the outputs of the two propagated layers:

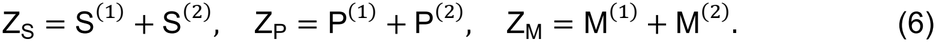

SEAReg was optimized using the Bayesian personalized ranking (BPR) loss^12^. Each training triplet (*i, j, k*) consisted of a spot *i*, a positive peak *j* detected at that spot, and a negative peak *k* not detected at the same spot. The spot–peak ranking score was 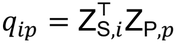. For the sampled multiset of triplets *T*, the loss was

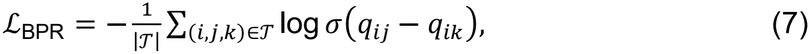

where *σ* denotes the logistic sigmoid function and log denotes the natural logarithm. For each spot, negative peaks were sampled uniformly with replacement from peaks not detected at that spot.

The initial embeddings of spots and peaks in each triplet were regularized as:

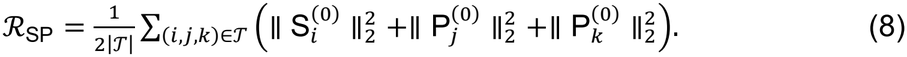

For models containing motif nodes, an additional regularization term for motif embeddings was defined as 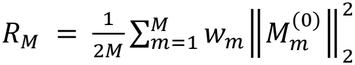. The weights *w*_*m*_ were proportional to max(*d*_*m*_, 1)^*α*^ and were normalized to have a mean of one, where *d*_*m*_ denotes the motif degree in the peak–motif graph (across all *M* modeled motifs) and *α* controls degree-based weighting.

The total loss was *L* = *L*_BPR_ + *λR*_SP_ + *λ*_M_*R*_M_, where *λ* and *λ*_M_ control the contributions of the two regularization terms.

For scalable training on all observed spot–peak edges, positive edges were partitioned per spot into computational shards (targeting 7 × 10^6^ triplets per shard, **Supplementary Table 2**) with shard-normalized spot–peak blocks and shared *W* and *H*_*n*_. Parameters were optimized with Adam (learning rate = 10^−3^, betas = (0.9, 0.999), *ε* = 10^−8^, weight decay = 0) with uniform negative sampling and periodic shard refreshing every 100 epochs (**Supplementary Table 2**).

### Multi-section joint training for developmental data

To integrate the four mouse embryonic brain developmental stages (E11.0, E13.5, E15.5 and E18.5) while limiting cross-stage mixing, SEAReg constructed a motif-free heterogeneous graph coupling section-specific spot embeddings through shared peak embeddings over the 120,380-peak index, confining spatial edges within sections and omitting explicit batch-alignment losses. At each of the 20 optimizer steps per global epoch, we averaged BPR and regularization losses across the four sections. The E11.0 and E13.5 shard sets were traversed twice per epoch and the E15.5 and E18.5 sets once (**Supplementary Tables 1 and 2**). To mitigate cross-stage sequencing-depth shifts while preserving sharp anatomical borders, a parameter-free adaptive depth gate calibrated every 50 epochs adjusted first-layer spot messages prior to spatial aggregation (**Supplementary Note 2**).

### Spatial domain identification, autocorrelation and benchmarking

Row *L*_2_-normalized spot embeddings were reduced to 20 principal components followed by 15-nearest-neighbor Euclidean graph construction and Louvain clustering^56^ tuned to the fixed domain counts *K* in **Supplementary Table 1** without reference annotations, with UMAP^13^ (min_dist = 0.08) used for visualization. Spatial autocorrelation was quantified by Moran’s *I*^16^, defined for spot values *x*_*i*_ with mean 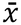 and row-standardized weights *w*_ij_ on a directed six-nearest-neighbor spatial graph as 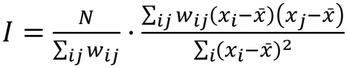. Single-section domain continuity on binary domain indicator maps was compared against Descart^5^, ArchR^14^ and Signac^15^ on matched spot sets and domain counts (**Fig. 2d, Fig. 4c** and **Supplementary Fig. 3c and 6b**).

In the four-stage developmental benchmark (7,118 spots; *K* = 16; 7,037 spots with reference anatomical annotations), SEAReg was compared against seven single-cell and spatial integration methods, Signac LSI^15^, Harmony^42^, SCALEX^43^, PeakVI^19^, STAligner^44^, GraphST^45^ and INSTINCT^6^, under matched cluster counts (**Supplementary Note 3**). We evaluated global clustering agreement using pooled ARI, NMI, AMI and FMI. Within-stage structure preservation weighted three stage-equalized metrics equally: within-stage ARI, neighborhood mean average precision over ⌈0.01*n*_stage_⌉ neighbors excluding self, and scaled Euclidean reference-label silhouette width (silhouette + 1)/2. Developmental structure fidelity averaged cross-stage shared-structure transfer *F*_1_ across ten shared structures with single-stage structure recovery *F*_1_ across five stage-specific structures (**Supplementary Table 3**). For transfer, we evaluated held-out reference annotations by assigning each domain its unique most frequent reference label from the other three stages (abstaining if a domain was absent in the other stages or tied for the top label). Recovery selected the union of complete domains maximizing the score for each stage-specific structure.

For held-out spot–peak link prediction on the E13 ATAC–RNA section (2,187 spots, 25,422 peaks and 3,883,477 detected pairs; **Supplementary Fig. 2f**,**g**), detected entries within each spot were randomly partitioned ten times into approximately 80% training (3,106,551 pairs), 10% validation (388,463 pairs) and 10% test (388,463 pairs) detections. For each held-out detection, we sampled ten originally undetected peaks from the same spot without replacement across the validation and test sets (3,884,630 originally undetected pairs in each set per replicate). Both SEAReg and PeakVI^19^ were trained on identical training edges with held-out pairs excluded for 300 epochs (3,000 optimizer updates). SEAReg scored candidate pairs using the unnormalized inner product of final propagated spot and peak embeddings optimized by the BPR objective (equation (7)), whereas PeakVI ranked pairs by decoder detection probability under a masked reconstruction loss (**Supplementary Note 3**); cosine normalization (PSS) was reserved for downstream spatial maps to isolate directional embedding alignment. We evaluated test performance using the stepwise average precision (AUPRC) and AUROC, and compared the two methods using a two-sided exact paired sign test across the ten splits for each metric, with Holm correction across the two metrics.

### Node association scoring, sequence-match evaluation and Peak2Gene linkage

In downstream analysis, spot, peak and motif embeddings were normalized as 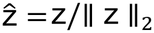, and associations between nodes were calculated using cosine similarity, 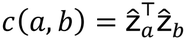. For a spot *s*, peak *p* and motif *m*, we defined three raw cosine scores, PSS(*s, p*) = *c*(*s, p*) (peak spatial score), MSS(*s, m*) = *c*(*s, m*) (motif spatial score) and MPAS(*m, p*) = *c*(*m, p*) (motif–peak association score). At each spot, the motif–peak pair spatial score averaged PSS and MSS after standardizing each feature across reference spots, MPSS(*s, m, p*) = [*Z*(PSS)_*s,p*_ + *Z*(MSS)_*s,m*_] / 2, where *Z* denotes centering on the feature mean and dividing by its population standard deviation. For **Fig. 3**, all 2,187 E13 spots were used as the reference set before restricting the analysis to the 226 D9/D7 spots.

To assess whether the embeddings retained sequence information used in the E13 ATAC–RNA graph (**Fig. 3b**), we ranked all 839 motifs by MPAS within each of the 25,422 peaks and compared PWM-hit enrichment across seven rank cutoffs against the global hit rate and 100 motif-degree-matched randomizations. Candidate peak–gene links for the E13 embryo (**Figs. 2h and 3f, g, and Supplementary Fig. 4e, f**) and P22 mouse brain (**Fig. 4** and **Supplementary Figs. 6g–i and 7b, d**) were computed from spot-matched raw ATAC and RNA counts using ArchR addPeak2GeneLinks^14^ (*k* = 100 nearest neighbors per group in TileMatrix-based IterativeLSI, 250-kb window, *r* ≥ 0.2 and link-level analytic FDR ≤ 0.1). RNA was imported with addGeneExpressionMatrix using strictMatch = TRUE and scaled to 10,000 NormCounts per spot. We used ceiling = 4 and binarize = FALSE for the ATAC Arrow files.

To quantify preferential association of each peak or motif with individual spatial domains, spot–feature cosine similarities were softmax-normalized across all spots at temperature 1, summed within each domain and divided by that domain’s overall spot fraction; the maximum across domains defined the maximum relative domain-association score (with 1 indicating uniform expectation; **Fig. 2g**). Top-50 spot fold enrichment divided the target-domain fraction among the 50 highest-ranked spots by the domain’s overall spot fraction (**Fig. 2j**).

### Embryonic forebrain interface analysis and spatial null models

To resolve local motif–peak dynamics across the E13 forebrain ventricular D9 (96 spots) and neuronal D7 (130 spots) domains (**Fig. 3c–g**), we ranked features by the target-domain mean spot–feature cosine minus the average of the other 12 domain means, retaining the top 50 motifs and the top 500 peaks detected in ≥ 5 target-domain spots, yielding 3,613 PWM-matched motif–peak pairs. Cross-domain edges in an undirected four-nearest-neighbor graph on the 226 spots identified 39 interface spots. Shortest-path distances to same-domain interface spots on a separate four-nearest-neighbor graph were divided by each domain’s maximum distance, assigned a negative sign in D9 or a positive sign in D7, and rescaled to [0,1] before the non-interface spots were divided into rank-quantile bins. Ten D9 bins, one 39-spot interface bin and ten D7 bins yielded 21 bins.

Standardized 21-bin MPSS profiles were grouped by average-linkage hierarchical clustering under Pearson correlation distance (*K* = 4) into four modules ordered by center of mass (M1–M4; **Fig. 3e**). Module clustering standardized each pair across its 21 bin means, whereas the Fig. 3e heatmap and module trajectories standardized each pair across the 226 ROI spots before bin averaging; **Fig. 3d** computed Spearman correlations across all 226 spots. Association strength with the interface coordinate across the 3,613 pairs was quantified by the median |*ρ*| (**Fig. 3d**) and compared with two 1,000-realization null models: (i) a spatial-axis null permuting 12 k-means spatial coordinate blocks while preserving within-block residuals; and (ii) a matched-pair null sampling non-selected PWM-supported pairs stratified across five rank bins of ROI detection, peak length, motif degree and peak motif-hit degree. Non-imputed chromVAR^18^ deviation z-scores in **Fig. 3f, g** used GC-content- and mean-accessibility-matched backgrounds.

### P22 mouse brain cross-section integration, ablation and network inference

We registered the independently modeled P22 ATAC and H3K27ac sections (**Fig. 4**) by matching the H3K27ac centroid and root-mean-square radius to those of the ATAC section. Domain spot counts were binned on a shared 80 × 80 grid and smoothed with a Gaussian kernel (*σ* = 1.5 bins). Cosine similarities between smoothed density maps were used to align CC/oligo, LV/VZ and cortical regions (**Fig. 4d**). Transcriptional correspondence used Spearman correlation between vectors of gene-wise differences in mean log1p(CP10K) expression between spots inside and outside each domain across the union of the top 1,500 highest-variance genes per section (1,754 genes detected in ≥ 1% of spots per section, excluding mt-, *Rpl* and *Rps* genes; **Fig. 4e**). Correspondence significance and registration robustness were evaluated across 20,000 domain-label permutations and 500 geometric/kernel perturbations (**Supplementary Fig. 5b, c**).

To identify candidate regional enhancers, we ranked non-blacklisted distal peaks (> 2 kb from GENCODE vM25 TSSs) with positive inside-minus-outside cosine specificity within each region and assay, retaining the top 10%, with H3K27ac support defined by matched-region candidate overlap (≥ 50 bp and ≥ 10% of ATAC width; **Fig. 4f**) and corroborated independently on the distal ATAC candidates overlapping measured H3K27ac peaks (≥ 50 bp and ≥ 10% of ATAC width; 2,228 in CC/oligo, 269 in LV/VZ and 2,599 in cortex), combining overlapping raw H3K27ac peaks by overlap-length weighting and comparing the matched region against the equal-weighted mean of the other two regions by matched-minus-mismatched contrasts in measured H3K27ac log1p(CP10K) (normalized per spot across all 87,043 measured input H3K27ac peaks). For each one-sided test, candidates were aggregated with equal weight across 1-Mb genomic blocks, using 4,000 bootstrap resamples and 4,000 sign-flip null draws based on 1-Mb genomic blocks (**Supplementary Fig. 5d**). Gene-wise log1p(CP10K) RNA z-scores for P2G targets of H3K27ac-supported ATAC peaks (577 CC/oligo, 60 LV/VZ and 720 cortical genes) were averaged per gene across the two RNA sections. We resampled genes 5,000 times to estimate 95% confidence intervals for the medians. For each target set, we compared expression in its region of origin with expression in each of the other two regions using one-sided gene-paired Wilcoxon signed-rank tests with joint Benjamini–Hochberg (BH) correction across all six contrasts.

After clustering, we refined regional assignments for the H3K4me3–RNA and H3K27me3–RNA sections using spatial correspondence and paired RNA signatures. In the H3K4me3–RNA and H3K27me3–RNA sections, paired RNA log1p(CP10K) z-scores were averaged across spots and available targets within each Fig. 4g set and region (568, 58 and 716 targets in H3K4me3–RNA; all 577, 60 and 720 in H3K27me3–RNA; **Supplementary Fig. 6d**). For the same target sets, promoter H3K4me3 (TSS ± 2 kb) and full gene-body H3K27me3 were quantified in genome-wide CP10K irrespective of peak calls, summarized by regional median z-scores across non-zero-variance genes (5,000 gene bootstraps; 576, 60 and 717 targets for H3K4me3 and 577, 60 and 717 for H3K27me3) and compared directionally on untransformed CP10K against the other two regions pooled relative to 20 background genes per target matched on gene length, global RNA and histone signals and detection rates (**Supplementary Fig. 6e, f**). Gaussian smoothing was applied only to genome browser tracks for visualization (**Supplementary Fig. 6g–i**).

To evaluate the functional contribution of cross-modality H3K27ac filtering (**Supplementary Fig. 5f** and **Supplementary Data 3**), distal ATAC candidates in each region were stratified into H3K27ac-supported versus H3K27ac-unsupported peaks and compared for the fraction carrying at least one ArchR P2G link (*r* ≥ 0.2, FDR ≤ 0.1; one-sided hypergeometric tests) and for peak-level maximum P2G correlation among linked peaks (two-sided Mann–Whitney *U* tests). Target genes linked exclusively to H3K27ac-unsupported distal ATAC peaks were evaluated for GO biological-process enrichment using the same 6,115-gene background and 6,351-test BH correction scheme as **Fig. 4h**.

Regional TF–enhancer–target networks (**Fig. 4i** and **Supplementary Fig. 7a, c**) combined the top 50 regional ATAC motifs, sequence PWM hits, positive regional TF RNA enrichment in the ATAC–RNA section, matched H3K27ac interval and measured signal support, ArchR P2G links (*r* ≥ 0.2, FDR ≤ 0.1) and positive target-gene regional RNA contrasts in both sections. Mapped JASPAR TFs were tested for regional RNA enrichment by one-sided Mann–Whitney U tests (BH FDR < 0.05).

### Human tonsil regulatory modules, external validation and receptor trajectories

To dissect spatially coordinated chromatin programs across germinal center (GC) and non-GC compartments in human tonsil (2,488 spots, 25,186 modeled peaks and 836 motifs; **Fig. 5**), we ranked technically eligible peaks and motifs by a composite spatial informativeness score combining dynamic range, Moran’s *I* and smoothed hotspot magnitude. We retained features at or above the 30th percentile of the score for their eligible feature set and with positive Moran’s *I* (17,630 peaks and 585 motifs). After robust standardization and 30-component PCA, MiniBatch k-means for peaks and k-means for motifs (*K* = 2) defined two peak modules (PM1 and PM2) and two motif modules (MM1 and MM2). GC outlines follow the regions annotated in the original tonsil study^2^ (**Fig. 5a**). Relative GC dominance across 20 signed-distance bins (12 µm per bin, −120 to +120 µm) from the boundaries of the three major D2 GC components (≥ 50 spots) was computed as

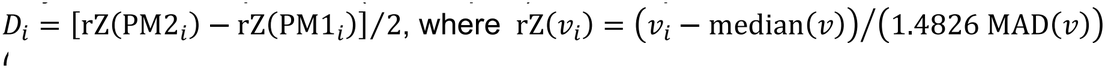

(**Fig. 5c**). **Fig. 5b** shows standard z-scores clipped to ±2.5. **Fig. 5c** shows *D*_*i*_ based on unclipped robust z-scores. Peak–motif module pairing maximized total spatial Pearson correlation and was tested by 999 toroidal shifts alongside dual-null log_2_ PWM enrichment and nominal two-sided paired *t*-tests within MM1 (*n* = 270) and MM2 (*n* = 315; **Fig. 5e**).

To anchor PM1 and PM2 to B-cell maturation states (**Fig. 5d** and **Supplementary Fig. 8a**), we evaluated chromatin accessibility contrasts in the external human tonsil scATAC-seq atlas^33^ across 15 B-cell and tonsillar states using donor-level state-versus-rest contrasts in percentage points, after reweighting opposite-module background peaks by accessibility and length and adjusting for sequencing depth and donor. Independently, spatial ATAC GeneScores were integrated with the external tonsil scRNA-seq reference^33^ using ArchR CCA and Seurat TransferData^57^, testing spot-level Spearman correlations between PM scores and transferred state scores against 2,499 nonzero toroidal translations. Two-sided empirical P values were jointly BH-adjusted across the 30 peak module–state combinations.

To trace B-cell differentiation (**Fig. 5f, g**), 150 high-confidence transferred anchors (50 naive, 50 activated/pre-GC and 50 GC, comprising 25 LZ GC and 25 DZ GC) were used to fit an 818-spot pseudotime trajectory via ArchR addTrajectory (20 bins). Published positive P2G links^33^ (*r* > 0.4, FDR < 0.01) mapped at ≥ 25% reciprocal overlap assigned 1,981 PM1 and 1,204 PM2 target genes (1,898 PM1 and 1,163 PM2 evaluable in external scRNA-seq) with dominant-module positive correlation weight fraction *Q* ≥ 0.60. We evaluated target accessibility along pseudotime using LSI-smoothed ATAC GeneScores and calculated external scRNA-seq program scores relative to expression-matched control genes across 21 donor–state pseudobulks.

To identify niche-sensing receptors along this transition (**Fig. 5h–j**), we first screened 3,509 P2G targets against OmniPath^34^ plasma-membrane transmembrane receivers (consensus score ≥ 2; 245 genes), required donor-balanced detection of at least 1% for a linked peak in the best external scATAC-seq state and at least 2% for the gene in the best external scRNA-seq state across at least two donors per assay (184 genes), and retained the 166 PM-specific receptor-associated genes meeting dominant-module weight *Q* ≥ 0.60 (111 PM1 and 55 PM2). Ward clustering of standardized 20-bin GeneScore profiles gave two trajectories per peak module (RT1–RT4). We assessed directional concordance from the sign of the spot-level GeneScore–pseudotime Spearman correlation and compared expression across B-cell states in external scRNA-seq (with pooled GC B cells in **Fig. 5j** and **Supplementary Fig. 8e** including cycling GC B cells).

### Developmental pallial trajectories and combinatorial *cis*-regulation

All 7,118 spots in the four-stage joint model had paired ATAC and RNA measurements, including 818 spots across seven pallial target groups: E11.0 D7 (P, 71 spots), E13.5–E18.5 D7 (V, 80, 95 and 155 spots) and E13.5–E18.5 D6 (M, 55, 116 and 246 spots). We formed a unit-normalized centroid for each of the 16 domains by pooling unit-normalized spot embeddings across the four stages. A peak was retained if its maximum cosine similarity to the pooled D6 or D7 centroid exceeded that to the other 14 pooled centroids and it met the stage-specific regional support criteria in at least one target group. Background domains in each stage excluded D6 and D7 and required at least 10 spots spanning at least three occupied 3 × 3 array-coordinate blocks.

For each stage–domain group *g*, its center 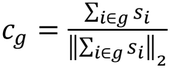 is the unit-normalized mean of its unit spot embeddings 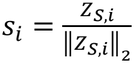. For a unit-normalized peak embedding 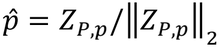 of peak *p*, the embedding specificity margin relative to the eligible same-stage non-pallial domains *B* was defined as:

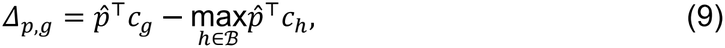

For normalized accessibility, we transformed raw ATAC fragment counts using *a*_*ip*_ = ln(1 + 10^4^*X*_*ip*_/*L*_*i*_), where *X*_*ip*_ is the count at peak *p* in spot *i* and *L*_*i*_ is the total across all 120,380 peaks for that spot. Regional support required a positive embedding margin *Δ*_*p,g*_ > 0, mean normalized accessibility of at least 0.035 and strictly above the pooled same-stage background mean, and raw peak detection in at least three target spots. Peaks were encoded as P (supported in D7) or N at E11.0 and as V (D7 only), M (D6 only), B (both) or N (neither) at E13.5–E18.5, defining 85 four-stage trajectories summarized by mean PSS and mean normalized accessibility (**Fig. 6d, e**).

For each of the 10,163 pallial peaks, we tested genes on the same chromosome whose TSS lay within 250 kb of the peak center and whose RNA was detected in at least 10 pallial spots. Forebrain spots (D0, D6, D7, D10, D14 and D15) were grouped within each stage and domain by Ward clustering of array coordinates into 174 disjoint spatial patches, targeting 12 spots per patch. We averaged spot-level log1p(CP10K) ATAC and RNA profiles within each patch. Patch means were residualized against an intercept and covariates formed by averaging spot-level log1p values of ATAC library size and detected RNA gene count within each patch. Pearson correlations of the residuals were evaluated by one-sided *t* tests (df = 170) with Benjamini–Hochberg (BH) adjustment of positive-tail *P* values across all 33,285 tests. Positive P2G support required *r*_patch_ ≥ 0.20 and *q*_pos_ < 0.05, yielding 1,618 supported peak–gene pairs across 877 unique target genes (**Fig. 6f, g, Supplementary Figs. 10b** and **11** and **Supplementary Data 5**).

To identify sequence regulators distinguishing developmental accessibility trajectories (**Fig. 6f** and **Supplementary Fig. 10c**), we scanned the 10,163 developmental study peaks against 879 JASPAR 2024 vertebrate CORE matrices^55^ using motifmatchr on mm10 (*P*<5×10^-5^) and aggregated hits to motif families. We tested motifs and families with score information ≥10 and hits in at least three peaks of the focal trajectory. Each focal trajectory was tested against the other two focal trajectories via a one-sided logistic Rao score test adjusting for GC fraction, log peak width and promoter proximity (peak interval within 2 kb of a TSS). We corrected motif tests and family tests separately by BH across all three trajectories (*q*<0.05).

To assess combinatorial *cis*-regulation among multi-peak developmental target genes (**Supplementary Fig. 11**), all 85 pallial accessibility trajectories were grouped into five ordered classes (Early-transient, Persistent-V, Late-V, Mantle-M and Other paths). Motif-family hit rates were compared between early-transient/persistent-V and late-V peaks targeting shared genes using two-sided Fisher’s exact tests (nominal P values). Across the 174 covariate-residualized forebrain patches, in-sample ordinary least-squares RNA *R*^*2*^ using all *k* P2G-supported peaks of each multi-path gene (n=256) was compared with the median *R*^*2*^ across 50 peak-count-matched random P2G sets and with the fit for each gene’s best single peak (two-sided paired Wilcoxon tests). Fits were also compared with those for single-peak target genes (n=593; two-sided Mann–Whitney U test). GO terms were compared by one-sided Fisher’s exact tests (nominal *P* values).

### Functional enrichment and genomic track visualization

We evaluated the Gene Ontology^27,28^ biological-process enrichment by one-sided hypergeometric tests on terms with background size 10 ≤ *K* ≤ 500. P22 brain analyses tested 441 CC/oligo, 46 LV/VZ and 532 cortical annotated targets against 6,115 GO-annotated P2G targets across 2,117 terms (joint BH across 6,351 tests; **Fig. 4h**). Developmental analyses tested unique GO-annotated Entrez target genes of each focal trajectory against 19,037 GO-annotated mouse genes across 6,464 terms (joint BH across 19,392 tests), calling enrichment at *q*<0.05, ≥3 overlapping genes and fold enrichment >1 (**Fig. 6f** and **Supplementary Fig. 10b**).

For E13 browser tracks, we calculated fragment coverage in 50-bp bins. For the paired section, we weighted fragments by multiplicity and scaled coverage per spot by 10,000 divided by the total count across 25,475 input peaks before filtering (**Fig. 2h** and **Supplementary Fig. 4e, f**). For the ATAC-only section, we used the genome-wide fragment count per spot as the denominator (**Supplementary Fig. 3g**). We then averaged normalized counts within each domain. P22 regional tracks displayed Gaussian-smoothed whole-genome CP10K alongside GENCODE vM25 models (**Fig. 4j** and **Supplementary Fig. 7b, d**). **Fig. 4j** shows raw MSS and PSS cosine values. For **Supplementary Fig. 7b, d**, we independently z-scored each motif and peak across all spots in the corresponding ATAC or H3K27ac section. Tonsil tracks combined 100-bp donor-balanced Tn5 insertion CPM with log1p(CP10K) scRNA-seq violins (**Fig. 5j** and **Supplementary Fig. 8e**). Developmental browser tracks show ATAC fragment endpoints per million total in-peak endpoints in 50-bp bins alongside regional pooled estimated RNA UMI CP10K (reconstructed from normalized counts) (**Fig. 6g** and **Supplementary Fig. 11c, e**). The tracks in **Supplementary Fig. 11c, e** used a five-bin sliding mean (250-bp footprint). For the local RNA maps in **Supplementary Figs. 10d–f and 11d, f**, we pooled estimated gene and library UMIs reconstructed from normalized RNA counts within each section using a Gaussian kernel and added 500 UMIs to the denominator before computing CP10K (**Supplementary Table 4**).

### Statistics and reproducibility

Sample sizes were determined by the available published data and the eligibility criteria for each analysis (**Supplementary Table 1**). For each receptor group (RT1– RT4), we compared gene expression across four B-cell states using Friedman tests, with genes as blocks and log-transformed normalized expression [ln(1 + CP10K)] averaged across the three donors for each gene and state (**Fig. 5i**). P values were BH-adjusted across the four tests. All permutation, toroidal-shift, block sign-flip and Monte Carlo empirical *P* values incorporated a plus-one correction, with test sidedness and BH multiple-testing families defined per analysis. We used fixed random seeds. Training seeds are listed in **Supplementary Table 2**.

## Data availability

We summarized the eight spatial epigenomics datasets analyzed in this study in **Supplementary Table 1**. Locations of tutorial inputs and original study accessions are listed on the [SEAReg tutorial data page](https://seareg.readthedocs.io/en/latest/data_access.html).

The E13 mouse embryo and postnatal day 22 (P22) mouse brain spatial epigenome–transcriptome datasets are available from the NCBI Gene Expression Omnibus (GEO) under GSE205055. The E13 ATAC and RNA records are GSM6801813 and GSM6799937, respectively. The P22 ATAC, H3K27ac, H3K4me3 and H3K27me3 fragment records are GSM6758285, GSM6704979, GSM6704980 and GSM6704978, with corresponding RNA records GSM6753043, GSM6753045, GSM6753046 and GSM6753044, respectively. The four-stage mouse embryonic brain MISAR-seq dataset is available from the National Omics Data Encyclopedia (NODE) under OEP003285. The spatial ATAC-seq datasets from Deng et al.^2^ are available from GEO under GSE171943 and include the independent 50-µm E13 embryo section (ME13_50um, GSM5238386) and the human tonsil section (GSM5238388). The external human tonsil single-cell ATAC-seq and RNA-seq reference datasets are available under GEO GSE165860 (BioProject PRJNA698360, SRA SRP304007).

External regulatory resources include OmniPath^34^ (snapshot, 11 August 2026) and JASPAR 2024 CORE vertebrate motifs^55^.

Source Data workbooks for **Figs. 2–6** and **Supplementary Data 1–5** contain plotting values, supporting results and analysis provenance. The Panel_Index worksheet in **Source Data Fig. 2** identifies the tables and files for the main and supplementary figure panels, including **Supplementary Fig. 6a–i** in **Source Data Fig. 4**. The Contents worksheet in each workbook describes the data tables and statistical results.

## Acknowledgements

This work has been supported by National Key R&D Program of China (no. 2025YFF1207900 to S.Z.), the National Natural Science Foundation of China (nos. 62473312 to S.-W.Z. and 32341013, 12326614 to S.Z.), the CAS Project for Young Scientists in Basic Research (no. YSBR-034 to S.Z.), and the Zhejiang Province Vanguard Goose-Leading Initiative (no. 2025C01114 to S.Z.).

## Author contributions

S.Z. conceived the project. M.X., D.D. and K.D. developed and implemented the SEAReg algorithm and analyses. M.X., D.D., K.D., S.-W.Z. and S.Z. evaluated the methods and wrote the manuscript. S.-W.Z. and S.Z. supervised the project.

## References

1. Ståhl, P. L. et al. Visualization and analysis of gene expression in tissue sections by spatial transcriptomics. Science 353, 78–82 (2016).

2. Deng, Y. et al. Spatial profiling of chromatin accessibility in mouse and human tissues. Nature 609, 375–383 (2022).

3. Zhang, D. et al. Spatial epigenome–transcriptome co-profiling of mammalian tissues. Nature 616, 113–122 (2023).

4. Wang, S. et al. Denoising spatial epigenomic data via deep matrix factorization. Nat. Comput. Sci. 6, 208–220 (2026).

5. Chen, X. et al. Descart: a method for detecting spatial chromatin accessibility patterns with inter-cellular correlations. Genome Biol. 25, 322 (2024).

6. Liu, Y. et al. INSTINCT: multi-sample integration of spatial chromatin accessibility sequencing data via stochastic domain translation. Nat. Commun. 16, 1247 (2025).

7. Dong, K. & Zhang, S. Network diffusion for scalable embedding of massive single-cell ATAC-seq data. Sci. Bull. 66, 2271–2276 (2021).

8. Dong, K. & Zhang, S. Joint reconstruction of cis-regulatory interaction networks across multiple tissues using single-cell chromatin accessibility data. Brief. Bioinform. 22, bbaa120 (2021).

9. Chen, H., Ryu, J., Vinyard, M. E., Lerer, A. & Pinello, L. SIMBA: single-cell embedding along with features. Nat. Methods 21, 1003–1013 (2024).

10. Tayyebi, Z., Pine, A. R. & Leslie, C. S. Scalable and unbiased sequence-informed embedding of single-cell ATAC-seq data with CellSpace. Nat. Methods 21, 1014–1022 (2024).

11. He, X. et al. LightGCN: simplifying and powering graph convolution network for recommendation. in Proceedings of the 43rd International ACM SIGIR Conference on Research and Development in Information Retrieval 639–648 (ACM, 2020).

12. Rendle, S., Freudenthaler, C., Gantner, Z. & Schmidt-Thieme, L. BPR: Bayesian personalized ranking from implicit feedback. in Proceedings of the Twenty-Fifth Conference on Uncertainty in Artificial Intelligence 452–461 (AUAI Press, 2009).

13. McInnes, L., Healy, J., Saul, N. & Großberger, L. UMAP: Uniform Manifold Approximation and Projection. J. Open Source Softw. 3, 861 (2018).

14. Granja, J. M. et al. ArchR is a scalable software package for integrative single-cell chromatin accessibility analysis. Nat. Genet. 53, 403–411 (2021).

15. Stuart, T., Srivastava, A., Madad, S., Lareau, C. A. & Satija, R. Single-cell chromatin state analysis with Signac. Nat. Methods 18, 1333–1341 (2021).

16. Moran, P. A. P. Notes on continuous stochastic phenomena. Biometrika 37, 17–23 (1950).

17. Bishop, K. M., Goudreau, G. & O’Leary, D. D. M. Regulation of area identity in the mammalian neocortex by Emx2 and Pax6. Science 288, 344–349 (2000).

18. Schep, A. N., Wu, B., Buenrostro, J. D. & Greenleaf, W. J. chromVAR: inferring transcription-factor-associated accessibility from single-cell epigenomic data. Nat. Methods 14, 975–978 (2017).

19. Ashuach, T., Reidenbach, D. A., Gayoso, A. & Yosef, N. PeakVI: a deep generative model for single-cell chromatin accessibility analysis. Cell Rep. Methods 2, 100182 (2022).

20. Kim, J. et al. Ttyh1 regulates embryonic neural stem cell properties by enhancing the Notch signaling pathway. EMBO Rep. 19, e45472 (2018).

21. Jaiswal, S. et al. CD47 is upregulated on circulating hematopoietic stem cells and leukemia cells to avoid phagocytosis. Cell 138, 271–285 (2009).

22. Jiang, F. et al. Simultaneous profiling of spatial gene expression and chromatin accessibility during mouse brain development. Nat. Methods 20, 1048–1057 (2023).

23. Bright, A. R. et al. Temporal control of progenitor competence shapes maturation in GABAergic neuron development in mice. Nat. Neurosci. 28, 1663–1675 (2025).

24. Scott, C. E. et al. SOX9 induces and maintains neural stem cells. Nat. Neurosci. 13, 1181–1189 (2010).

25. Mall, M. et al. Myt1l safeguards neuronal identity by actively repressing many non-neuronal fates. Nature 544, 245–249 (2017).

26. Creyghton, M. P. et al. Histone H3K27ac separates active from poised enhancers and predicts developmental state. Proc. Natl Acad. Sci. USA 107, 21931–21936 (2010).

27. Ashburner, M. et al. Gene Ontology: tool for the unification of biology. Nat. Genet. 25, 25–29 (2000).

28. The Gene Ontology Consortium. The Gene Ontology knowledgebase in 2026. Nucleic Acids Res. 54, D1779–D1792 (2026).

29. Stolt, C. C. et al. SoxD proteins influence multiple stages of oligodendrocyte development and modulate SoxE protein function. Dev. Cell 11, 697–709 (2006).

30. Stolt, C. C. et al. The Sox9 transcription factor determines glial fate choice in the developing spinal cord. Genes Dev. 17, 1677–1689 (2003).

31. Stolt, C. C. et al. Terminal differentiation of myelin-forming oligodendrocytes depends on the transcription factor Sox10. Genes Dev. 16, 165–170 (2002).

32. Schaeren-Wiemers, N. et al. The raft-associated protein MAL is required for maintenance of proper axon–glia interactions in the central nervous system. J. Cell Biol. 166, 731–742 (2004).

33. King, H. W. et al. Integrated single-cell transcriptomics and epigenomics reveals strong germinal center-associated etiology of autoimmune risk loci. Sci. Immunol. 6, eabh3768 (2021).

34. Türei, D. et al. Integrated intra- and intercellular signaling knowledge for multicellular omics analysis. Mol. Syst. Biol. 17, e9923 (2021).

35. Reif, K. et al. Balanced responsiveness to chemoattractants from adjacent zones determines B-cell position. Nature 416, 94–99 (2002).

36. Pereira, J. P., Kelly, L. M., Xu, Y. & Cyster, J. G. EBI2 mediates B cell segregation between the outer and centre follicle. Nature 460, 1122–1126 (2009).

37. Green, J. A. et al. The sphingosine 1-phosphate receptor S1P2 maintains the homeostasis of germinal center B cells and promotes niche confinement. Nat. Immunol. 12, 672–680 (2011).

38. Acharya, M. et al. CD23/FcεRII: molecular multi-tasking. Clin. Exp. Immunol. 162, 12–23 (2010).

39. Allen, C. D. C. et al. Germinal center dark and light zone organization is mediated by CXCR4 and CXCR5. Nat. Immunol. 5, 943–952 (2004).

40. Victora, G. D. et al. Identification of human germinal center light and dark zone cells and their relationship to human B-cell lymphomas. Blood 120, 2240–2248 (2012).

41. Dent, A. L., Shaffer, A. L., Yu, X., Allman, D. & Staudt, L. M. Control of inflammation, cytokine expression, and germinal center formation by BCL-6. Science 276, 589–592 (1997).

42. Korsunsky, I. et al. Fast, sensitive and accurate integration of single-cell data with Harmony. Nat. Methods 16, 1289–1296 (2019).

43. Xiong, L. et al. Online single-cell data integration through projecting heterogeneous datasets into a common cell-embedding space. Nat. Commun. 13, 6118 (2022).

44. Zhou, X., Dong, K. & Zhang, S. Integrating spatial transcriptomics data across different conditions, technologies and developmental stages. Nat. Comput. Sci. 3, 894–906 (2023).

45. Long, Y. et al. Spatially informed clustering, integration, and deconvolution of spatial transcriptomics with GraphST. Nat. Commun. 14, 1155 (2023).

46. Sansom, S. N. et al. The level of the transcription factor Pax6 is essential for controlling the balance between neural stem cell self-renewal and neurogenesis. PLoS Genet. 5, e1000511 (2009).

47. Nagao, M., Ogata, T., Sawada, Y. & Gotoh, Y. Zbtb20 promotes astrocytogenesis during neocortical development. Nat. Commun. 7, 11102 (2016).

48. Li, H. et al. Transcription factor MEF2C influences neural stem/progenitor cell differentiation and maturation in vivo. Proc. Natl Acad. Sci. USA 105, 9397–9402 (2008).

49. Alcamo, E. A. et al. Satb2 regulates callosal projection neuron identity in the developing cerebral cortex. Neuron 57, 364–377 (2008).

50. Guo, P. et al. Integrative spatial profiling of 3D genome organization and gene expression in tissue. Cell 189, 7177–7195.e11 (2026).

51. Wang, P. et al. Spatial chromatin architecture and accessibility co-profiling of mammalian tissues. Nat. Methods 23, 2015–2028 (2026).

52. Chen, Z. et al. Spatially resolved chromatin architectures in mammalian brain tissues. Nat. Methods 23, 2029–2041 (2026).

53. Dong, K. & Zhang, S. Deciphering spatial domains from spatially resolved transcriptomics with an adaptive graph attention auto-encoder. Nat. Commun. 13, 1739 (2022).

54. Schep, A. motifmatchr: fast motif matching in R. R package version 1.26.0. Bioconductor 10.18129/B9.bioc.motifmatchr (2024).

55. Rauluseviciute, I. et al. JASPAR 2024: 20th anniversary of the open-access database of transcription factor binding profiles. Nucleic Acids Res. 52, D174–D182 (2024).

56. Blondel, V. D., Guillaume, J.-L., Lambiotte, R. & Lefebvre, E. Fast unfolding of communities in large networks. J. Stat. Mech. 2008, P10008 (2008).

57. Stuart, T. et al. Comprehensive integration of single-cell data. Cell 177, 1888–1902.e21 (2019).

