## Supplemental Text and Figures for "SEAReg decodes multi-scale chromatin regulation from spatial epigenomics data across diverse tissues, modalities and developmental stages"

*To whom correspondence should be addressed. Shao-Wu Zhang, Tel: +86-29-88431308; Email: zhangsw@nwpu.edu.cn. Shihua Zhang, Tel: +86-10-82541360; Email: zsh@amss.ac.cn.

### Table of Contents


- Supplementary Notes ... 3
  - Supplementary Note 1: Extended validation on an independent 50-µm E13 mouse embryo spatial ATAC-seq dataset ... 3
  - Supplementary Note 2: Boundary-preserving adaptive depth gating for multi-section integration ... 3
  - Supplementary Note 3: Comparisons with other methods ... 4
- Supplementary Figures ... 6
- Supplementary Tables ... 23
- Supplementary Data ... 27
- Supplementary References ... 27

### Supplementary Notes

#### Supplementary Note 1: Extended validation on an independent 50-µm E13 mouse embryo spatial ATAC-seq dataset.

To evaluate SEAReg on an independent spatial chromatin accessibility platform without paired transcriptomic measurements, we analyzed the 50-µm E13 mouse embryo spatial ATAC-seq section ME13_50um (GSE171943, GSM5238386) from Deng *et al.*[1] comprising 2,275 tissue spots (**Supplementary Fig. 3a**). Retaining 31,284 peaks on standard chromosomes and scanning peak sequences with motifmatchr[2] against JASPAR 2024[3] vertebrate PWMs ($P < 10^{-5}$) yielded 844 motif nodes for 64-dimensional SEAReg embedding (**Supplementary Tables 1** and **2**). Row $L_2$-normalized spot embeddings (20 PCs, 15-nearest-neighbor graph) were clustered in Scanpy[4] with igraph[5] Louvain[6] to identify $K = 17$ spatial domains (**Supplementary Fig. 3b, d**). Compared against Descart[7], Signac[8] and ArchR[9] at matched $K = 17$, SEAReg achieved higher spatial continuity as measured by Moran’s $I$[10] on a six-nearest-neighbor PySAL[11] spatial graph (median $I$ = 0.722 versus 0.398 for Descart, 0.239 for ArchR and 0.139 for Signac; **Supplementary Fig. 3c**).

Joint UMAP[12] visualization operated directly on all 34,403 $L_2$-normalized spot, peak and motif embeddings (**Supplementary Fig. 3e**), where 13 representative domain-associated features (six motifs and seven peaks) achieved Moran’s $I = 0.826–0.884$ and maximum relative domain-association scores $= 1.15–1.58$ (**Supplementary Fig. 3e, f**). For the D3, D14 and D16 display pairs, both the motif and the peak were required to have a strict majority of target-domain spots in each of their 20-, 30- and 50-nearest-spot neighborhoods in the joint UMAP. In embryonic liver domain D7, SEAReg prioritized the hematopoietic motif GATA1::TAL1 (MA0140.3; $\mathrm{FPR} = 10^{-5}$) paired with Peak1 (Chr16:49,800,042–49,800,320), located 212 bp upstream of the *Cd47* TSS. In D7, Peak1 was detected in 34.5% of spots (48/139) compared with $\leq 5.6\%$ in other domains and accompanied by elevated ArchR *Cd47* gene scores (median $\log_2(\mathrm{GeneScore} + 1)$ = 0.549 in D7 versus 0.421–0.440 in the four displayed background domains; **Supplementary Fig. 3g**). Both the GATA1::TAL1 motif and Peak1 sharply recovered D7 in SEAReg spatial cosine maps and placed all 50 top-ranked spots (50/50, 100%; $16.4 \times$ expected) in D7 (**Supplementary Fig. 3h, i** and **Supplementary Data 1**).

#### Supplementary Note 2: Boundary-preserving adaptive depth gating for multi-section integration.

In multi-section developmental spatial ATAC-seq data, per-spot fragment depth varies across spots and stages, which can shift the first-layer peak-to-spot message $h_i$ whereas naive spatial smoothing risks blurring sharp anatomical borders. SEAReg therefore applies a parameter-free, gradient-detached adaptive depth gate within each section. At initialization, each spot’s local deviation in $\log_2(\mathrm{degree} + 1)$ from its spatial-neighbor mean is mapped to a section-specific base gate $g_i \in [0,1]$ by isotonic regression against 1,000 within-section permutations. Every 50 epochs, recalibration weights the observed and permuted deviations by the median-scaled Euclidean distance between $h_i$ and its spatial-neighbor mean after unit-normalizing both, yielding the updated $g_i$. Using neighbor source weights $(1 - g_j)$ over the symmetrically normalized within-section spatial operator $W$ (with denominator floor $10^{-8}$), the neighbor-weighted local reference message $c_i$ is:

$$c_i = \frac{\sum_j W_{ij}(1 - g_j)h_j}{\max(\sum_j W_{ij}(1 - g_j), 10^{-8})} \tag{S1}$$

We defined the local correction vector as $v_i = c_i - h_i$ and partitioned the neighbors of spot $i$ into eight angular sectors. Directional message contrasts between opposite half-planes relative to within-neighbor dispersion define a local boundary score $P_i \in [0,1]$. The directional alignment of $v_i$ with the axis separating the two half-plane backgrounds defines a cross-boundary risk $\rho_i \in [0,1]$. Their product defines a boundary-protected upper cap $U_i = 1 - P_i\rho_i$ and base shrinkage $r_i = g_iU_i$. The local gain $a_i$ scales the base shrinkage by the distance from the ungated spatial-neighbor mean to $c_i$, divided by the norm of $v_i$, and is capped at the smaller of the base shrinkage and the unused capacity. Incorporating neighbor-weighted directional coherence $C_i$ yields the coherence-adjusted coefficient $\beta_i = r_i + a_iC_i \leq U_i$ and remaining shrinkage capacity $H_i = \max(0, U_i - \beta_i)$. For spots with all four cardinal neighbors, the local interior outlier evidence is weighted by directional alignment to define $Q_i$. Each section uses a residual multiplier $\eta \in [0, 0.03]$, obtained as the mean of 0.03 times the local quality score $Q_i$, weighted by the remaining capacity times the correction-vector norm over eligible spots. Eligibility requires all four cardinal neighbors, full eight-sector coverage and sufficient neighbor weight and correction norm. A zero total weight gives a zero multiplier. We denote spot eligibility by $1_{\text{elig}}(i)$ (1 for eligible spots and 0 otherwise); when eight-sector coverage or effective neighbor weight is insufficient, the coherence-adjusted coefficient falls back to $\beta_i = g_i$ without boundary capping or coherence gain. The gated first-layer spot message before adding $r_sWS^{(0)}$ is:

$$\tilde{h}_i = h_i + \left(\beta_i + \eta 1_{\text{elig}}(i)H_i\right)(c_i - h_i) \tag{S2}$$

All gate coefficients and scaling factors are detached from automatic differentiation and introduce no trainable parameters. The second propagation layer applies the ungated propagation update, retaining the spatial residual term (main-text equation (3)), and exported developmental embeddings use the epoch-500 gate refresh and the sum of both propagation layers (**Supplementary Tables 1** and **2**).

#### Supplementary Note 3: Comparisons with other methods.

For the E13 held-out spot–peak link prediction benchmark (**Supplementary Fig. 2f, g**), PeakVI was run using scvi-tools v1.5.2, ranking candidate spot–peak pairs by decoder detection probability ($p \times d \times f$) while masking held-out validation and test entries from the reconstruction loss. For single-section spatial domain benchmarking (**Figs. 2c, d** and **4b, c**, and **Supplementary Fig. 3b, c**), Descart was applied using the Python package Descart following its official documentation at https://github.com/likeyi19/Descart; ArchR was applied using the R package ArchR v1.0.2 following its official tutorial at https://www.archrproject.com; and Signac was applied using the R package Signac v1.17.1 (with Seurat v5.6.0) following its spatial and single-cell ATAC-seq vignettes at https://stuartlab.org/signac/. For the two additional P22 sections (Supplementary Fig. 6a, b), we ran Descart on nonempty chromosomal peaks, ArchR v1.0.2 on fragment-derived tile matrices and Signac v1.16.0 with Seurat v5.4.0 on peak counts. We matched the number of domains to ten per section and aligned display colors by maximum overlap with SEAReg domains within each section. For the four-stage mouse embryonic brain integration benchmark (**Fig. 6b**, **Supplementary Fig. 9** and **Supplementary Table 3**), Signac LSI was applied using the R package Signac v1.17.1; Harmony was applied on the Signac LSI embeddings using the R package harmony v2.0.5 following its documentation at https://portals.broadinstitute.org/harmony/; SCALEX was applied using the Python package scalex v1.0.4 following its ATAC-seq integration tutorial at https://scalex.readthedocs.io/; PeakVI was applied using the Python package scvi-tools v1.5.2 following its documentation at https://docs.scvi-tools.org/; STAligner was applied using the Python package STAligner v1.0.0 following its documentation at https://staligner.readthedocs.io/; GraphST was applied using the Python package GraphST v1.1.1 following its documentation at https://deepst-tutorials.readthedocs.io/; and INSTINCT was applied using the Python package INSTINCT following its MISAR-seq tutorial at https://github.com/yyLIU12138/INSTINCT. The common ATAC input to STAligner, GraphST and INSTINCT retained 58,105 peaks detected in at least 213 of the 7,118 spots. For fair comparison, clustering resolutions or component counts for all competing methods were tuned to match the target domain count of each benchmark dataset (**Supplementary Table 1**).

### Supplementary Figures

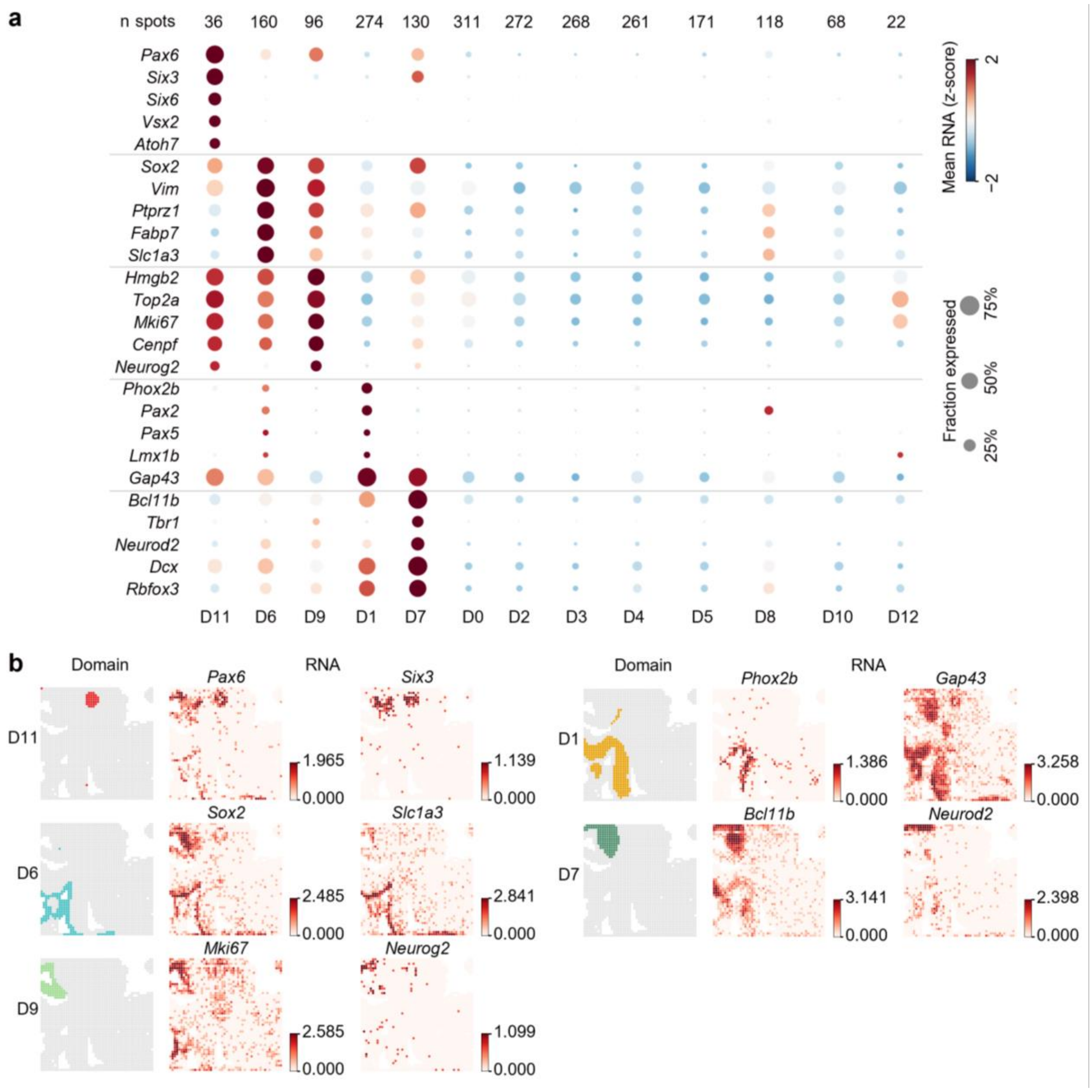



**Supplementary Fig. 1 | Marker gene expression across spatial domains in the E13 mouse embryo**.
**a**, Transcriptomic annotation of all 13 SEAReg spatial domains using 25 marker genes (dot size, fraction of expressing spots; color, gene-wise mean log1p RNA *z*-score; column numbers, domain spot counts; **Supplementary Table 4**). **b**, Spatial validation of representative domain markers (log1p raw RNA counts; color upper limits at the 99th percentile per gene) across D11, D6, D9, D1 and D7.

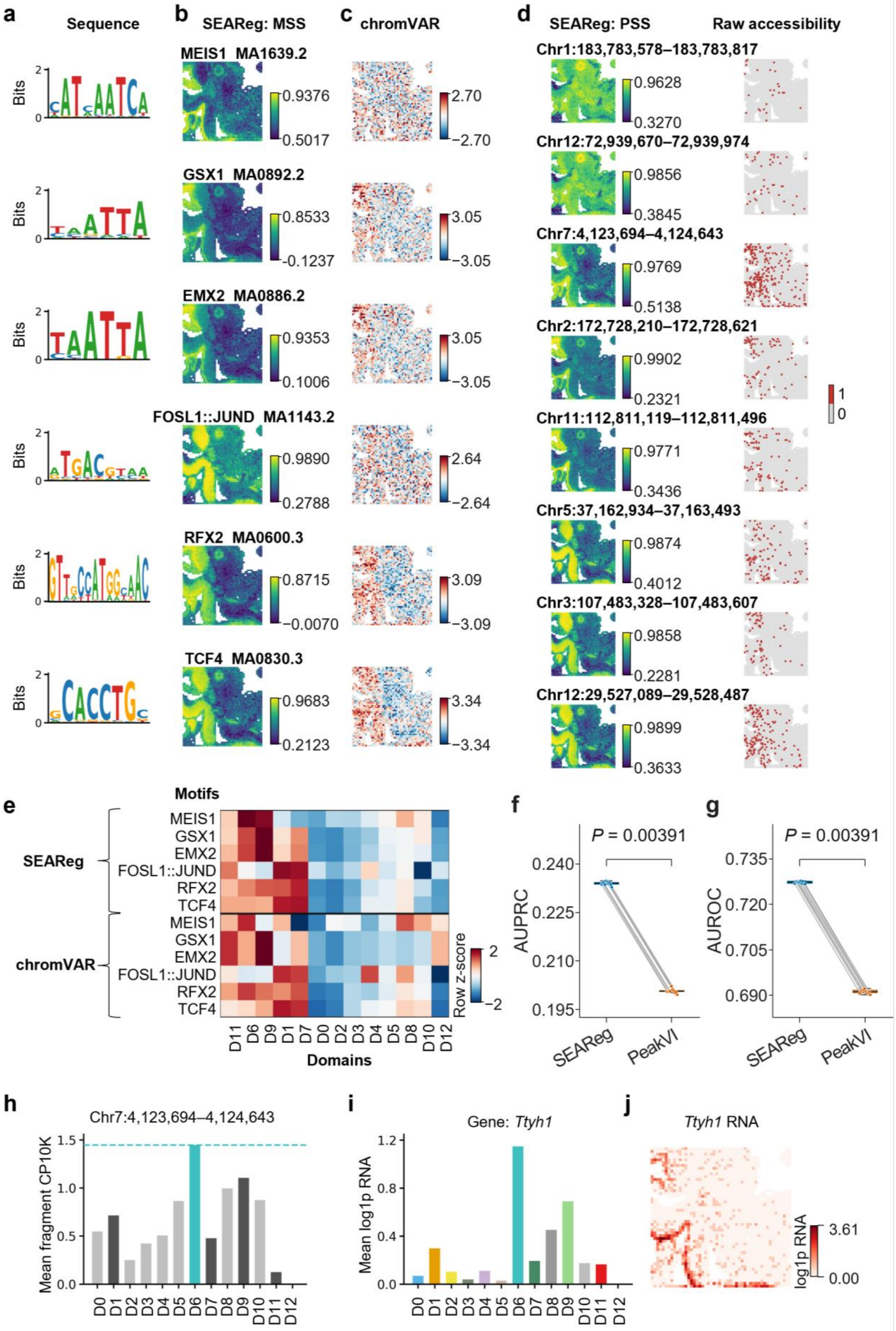

a
Sequence
Bits
2
0
Bits
2
0
Bits
2
0
Bits
2
0
Bits
2
0
Bits
2
0
b
SEAReg: MSS
MEIS1 MA1639.2
0.9376
0.5017
GSX1 MA0892.2
0.8533
-0.1237
EMX2 MA0886.2
0.9353
0.1006
FOSL1::JUND MA1143.2
0.9890
0.2788
RFX2 MA0600.3
0.8715
−0.0070
TCF4 MA0830.3
0.9683
0.2123
c
chromVAR
2.70
−2.70
3.05
−3.05
3.05
−3.05
2.64
−2.64
3.09
−3.09
3.34
−3.34
d
SEAReg: PSS
Raw accessibility
Chr1:183,783,578–183,783,817
0.9628
0.3270
Chr12:72,939,670–72,939,974
0.9856
0.3845
Chr7:4,123,694–4,124,643
0.9769
0.5138
Chr2:172,728,210–172,728,621
0.9902
0.2321
Chr11:112,811,119–112,811,496
0.9771
0.3436
Chr5:37,162,934–37,163,493
0.9874
0.4012
Chr3:107,483,328–107,483,607
0.9858
0.2281
Chr12:29,527,089–29,528,487
0.9899
0.3633
1
0
e
Motifs
SEAReg
MEIS1
GSX1
EMX2
FOSL1::JUND
RFX2
TCF4
chromVAR
MEIS1
GSX1
EMX2
FOSL1::JUND
RFX2
TCF4
D11 D6 D9 D1 D7 D0 D2 D3 D4 D5 D8 D10 D12
Domains
Row z-score
2
−2
f
P = 0.00391
AUPRC
0.240
0.225
0.210
0.195
SEAReg
PeakVI
g
P = 0.00391
AUROC
0.735
0.720
0.705
0.690
SEAReg
PeakVI
h
Chr7:4,123,694–4,124,643
Mean fragment CP10K
1.5
1.0
0.5
0.0
D0 D1 D2 D3 D4 D5 D6 D7 D8 D9 D10 D11 D12
i
Gene: Ttyh1
Mean log1p RNA
1.2
0.8
0.4
0.0
D0 D1 D2 D3 D4 D5 D6 D7 D8 D9 D10 D11 D12
j
Ttyh1 RNA
log1p RNA
3.61
0.00

**Supplementary Fig. 2 | Spatial motif and peak associations, held-out spot–peak link prediction and *Ttyh1* locus evidence in the E13 mouse embryo.**
**a**, Sequence logos of the six domain-enriched TF motifs highlighted in **Fig. 2f, g**. **b**, **c**, Comparison of spatial TF activity recovery between SEAReg spot–motif cosine maps (**b**) and non-imputed chromVAR deviation *z*-scores (c). **d**, Spatial signal recovery comparing SEAReg spot–peak cosine maps with sparse binary ATAC accessibility for the eight domain-enriched peaks in **Fig. 2f, g**. **e**, Domain-level comparison of standardized SEAReg MSS and chromVAR deviations across all 13 domains. **f**, **g**, Held-out spot–peak link prediction on the E13 ATAC–RNA section (2,187 spots and 25,422 peaks; 10 random per-spot 80%/10%/10% splits with 10 within-spot unobserved controls per positive), assessed by AUPRC (**f**) and AUROC (**g**). Connected points show SEAReg and PeakVI on the same split; boxes show medians and IQRs with 1.5 × IQR whiskers. SEAReg outperformed PeakVI in all 10 splits for both metrics (mean AUPRC 0.234 versus 0.201; mean AUROC 0.727 versus 0.691; two-sided exact paired sign test, Holm-adjusted $P = 0.00391$; **Methods** and **Supplementary Note 3**). **h–j**, Locus-level corroboration of D6 specificity at *Ttyh1*, showing domain mean Peak1 accessibility (CP10K; **h**), domain mean *Ttyh1* RNA (**i**) and whole-section *Ttyh1* spatial expression (**j**).

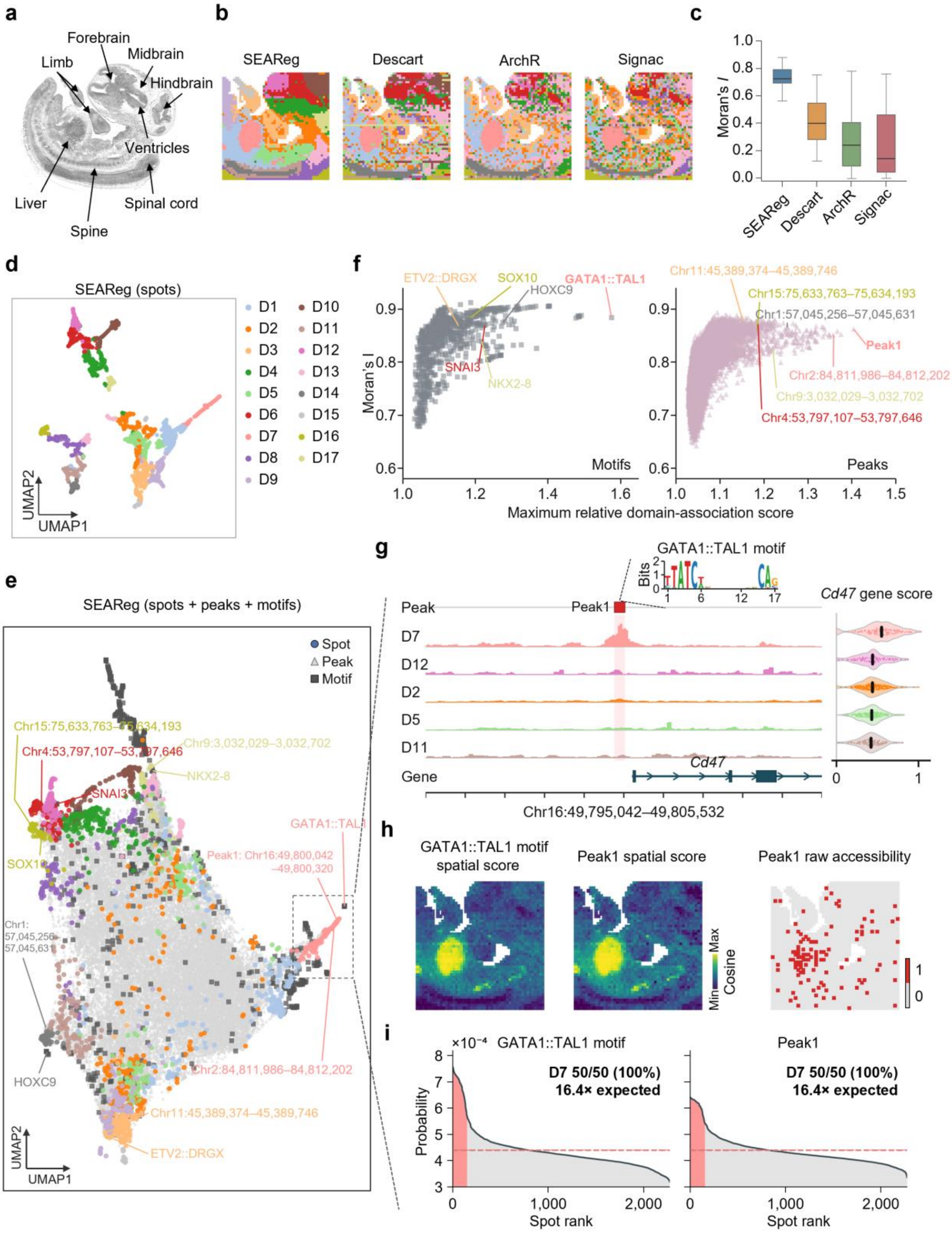


**Supplementary Fig. 3 | Spatial domains and regulatory features in a 50-μm E13 mouse embryo ATAC-seq section.**

**a**, Anatomical reference of the independent 50-μm E13 mouse embryo spatial ATAC-seq section without paired RNA (2,275 spots). **b**, **c**, Cross-method comparison of spatial domain delineation ($K = 17$; **b**) and domain spatial continuity by Moran’s $I$ (**c**; $n = 17$ domains per method; medians, IQRs and $1.5 \times IQR$ whiskers). **d**, **e**, Spot UMAP (**d**) and joint co-embedding of 2,275 spots, 31,284 peaks and 844 TF motifs (**e**) linking 13 representative features to domains (dashed box, D7 GATA1::TAL1/Peak1 locus). **f**, Spatial coherence (Moran’s $I$ on the same six-nearest-neighbor graph as c) versus domain selectivity across all motifs (left) and peaks (right), labeled as in e. **g**, Unimodal locus prioritization of D7-enriched Peak1 (Chr16:49,800,042–49,800,320) and its GATA1::TAL1 motif near *Cd47*, showing regional ATAC-seq tracks and ArchR *Cd47* gene score ($\log_2(GeneScore + 1)$) violins across D7 and four background domains (black bars, medians; **Supplementary Note 1**). **h**, **i**, Signal recovery comparing SEAReg cosine maps with binary Peak1 accessibility (**h**) and top-50 D7 enrichment in ranked softmax weights (**i**; 50/50 for both features; dashed line, uniform weight).

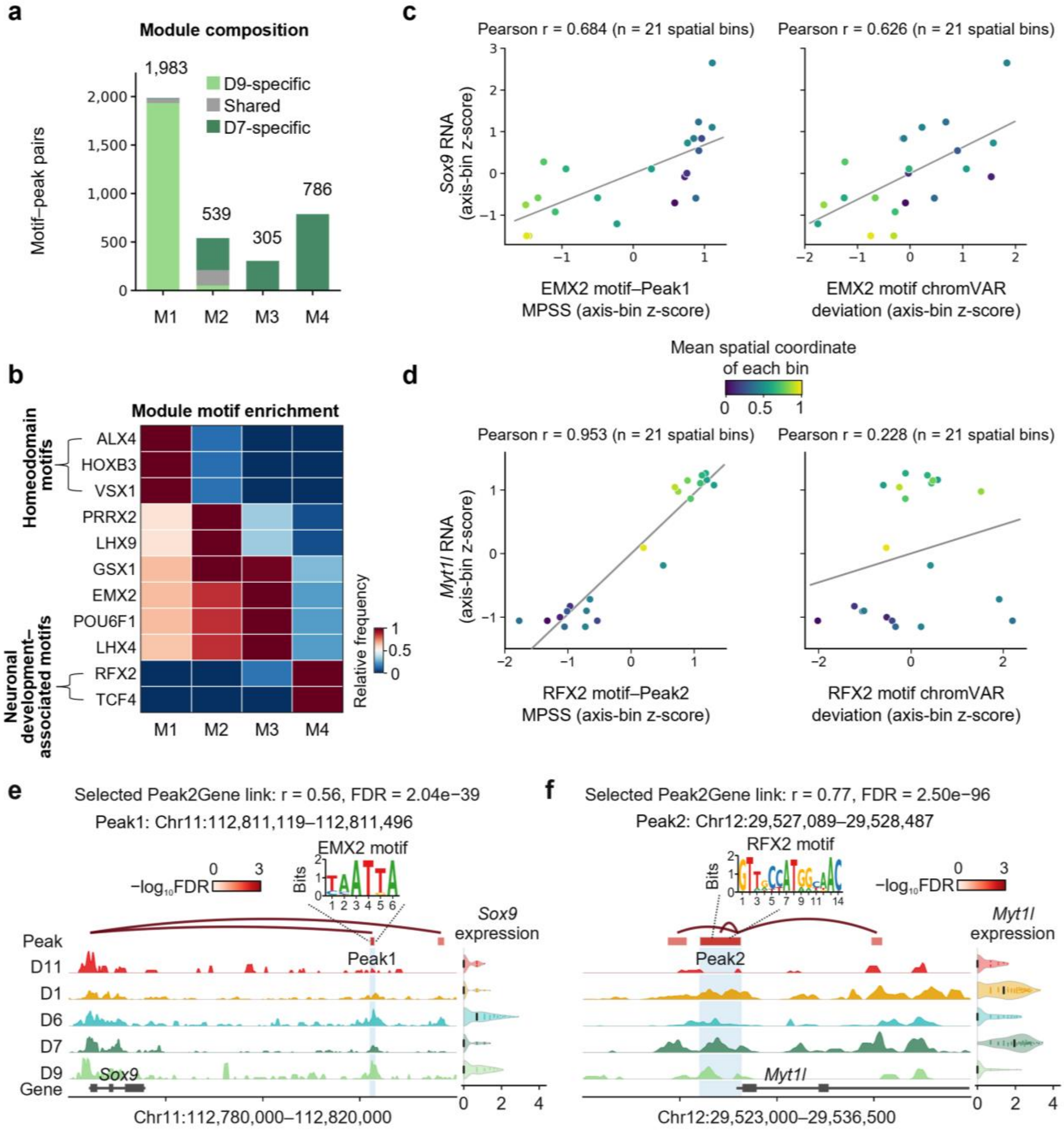


**Supplementary Fig. 4 | Module motif enrichment, paired axis-bin correlations and genomic tracks across the embryonic forebrain interface.**
**a**, Selection-class composition of interface modules M1–M4 (1,983, 539, 305 and 786 pairs) across D9-specific, shared and D7-specific motif–peak pairs. **b**, Motif–peak pair frequencies for 11 representative TFs across M1–M4, normalized to each motif’s maximum. **c, d**, Quantitative comparison of 21-bin target-RNA correlation between SEAReg MPSS (left) and chromVAR deviations (right) for EMX2–Peak1–*Sox9* (**c**; Pearson $r = 0.684$ versus $0.626$) and RFX2–Peak2–*Myt1l* (**d**; $r = 0.953$ versus $0.228$), colored by bin spatial coordinate (0–1; **Methods**). **e, f**, Locus-level support of the **Fig. 3f, g** pairs, EMX2–Peak1–*Sox9* (**e**; $r = 0.56$, $FDR = 2.04 \times 10^{-39}$) and RFX2–Peak2–*Myt1l* (**f**; $r = 0.77$, $FDR = 2.50 \times 10^{-96}$), displayed as in **Fig. 2h** across five domains (black bars, medians).

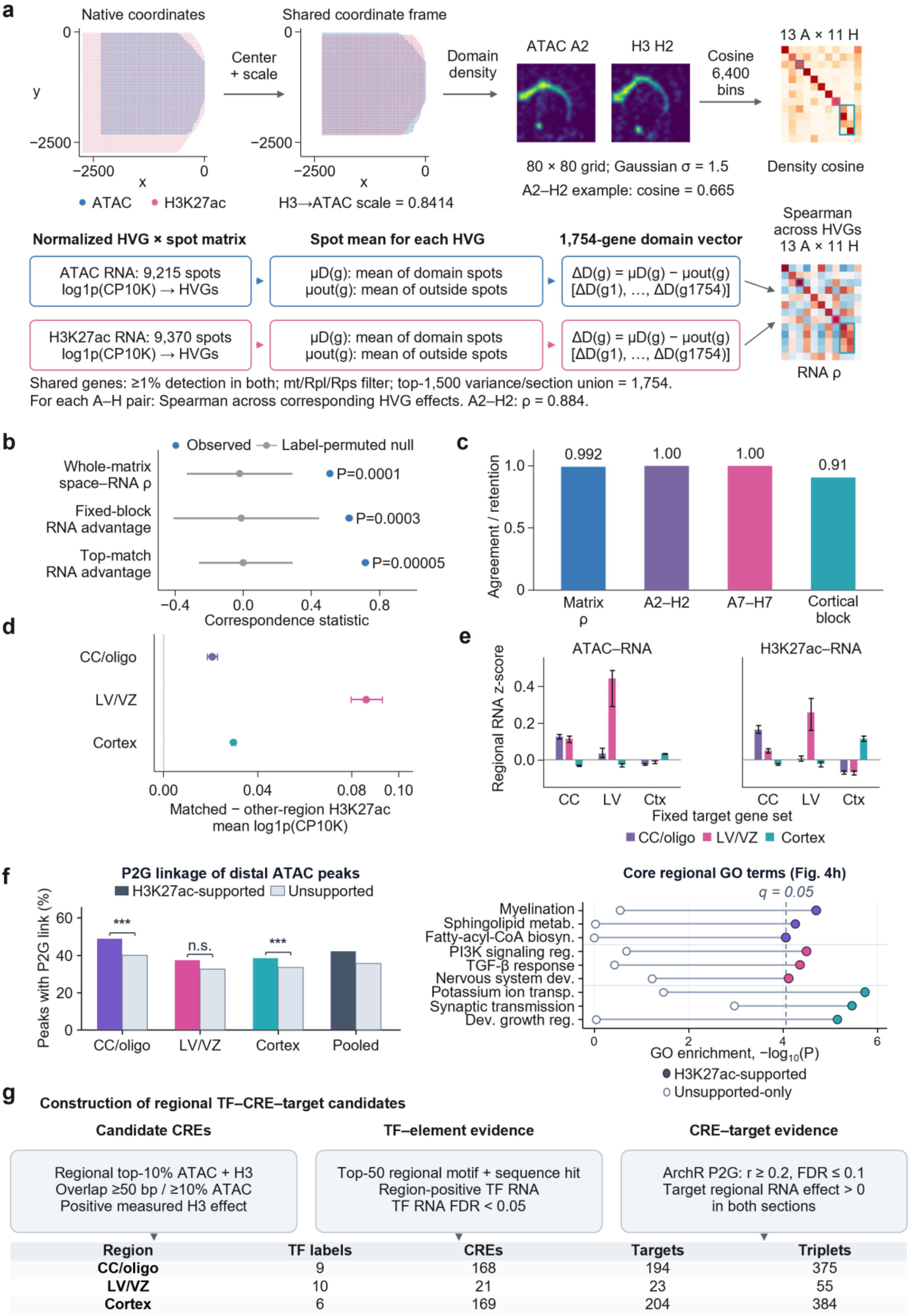


| Region | TF labels | CREs | Targets | Triplets |
| --- | --- | --- | --- | --- |
| **CC/oligo** | 9 | 168 | 194 | 375 |
| **LV/VZ** | 10 | 21 | 23 | 55 |
| **Cortex** | 6 | 169 | 204 | 384 |

**Supplementary Fig. 5 | Cross-profile correspondence and regional network construction in the P22 mouse brain.**

**a**, Workflow for cross-section coordinate registration, Gaussian domain-density matching and HVG expression alignment between independently modeled P22 ATAC and H3K27ac sections. b, Statistical validation of matched-RNA correspondence against 20,000 domain-label permutations (means and 2.5th–97.5th percentiles). **c**, Robustness of spatial domain alignment across 500 geometric and kernel perturbations. **d**, Direct chromatin-signal corroboration showing overlap-length-weighted matched-minus-other-region (equal-weighted mean of the two mismatched regions) H3K27ac log1p(CP10K) contrasts (normalized per spot across all 87,043 measured input H3K27ac peaks) at distal ATAC candidates overlapping measured H3K27ac peaks (≥50 bp and ≥10% of ATAC peak width; n = 2,228, 269 and 2,599 peaks; equal-weighted 1-Mb genomic-block means and 95% block-bootstrap CIs). **e**, Section-specific transcriptional validation of prioritized enhancer targets ($n = 577$, 60 and 720 genes; medians and 95% gene-bootstrap CIs across 5,000 resamples). **f**, Ablation validating cross-modality H3K27ac filtering by P2G linkage rate (left; within-region one-sided hypergeometric tests, ***$P < 0.001$; n.s., $P = 0.159$; pooled bars shown as descriptive summary across 8,569 region–peak entries) and regional GO enrichment across the nine **Fig. 4h** terms (right; $-\log_{10} P$; filled circles, H3K27ac-supported targets, 9/9 at global BH $q < 0.05$; open circles, exclusively H3K27ac-unsupported targets, 0/9; vertical dashed line, H3K27ac-supported global BH $q = 0.05$). **g**, TF–CRE–target filtering criteria and counts of retained triplets in CC/oligo (375), LV/VZ (55) and cortex (384), corresponding to 353, 55 and 360 distinct TF–target edges, respectively.

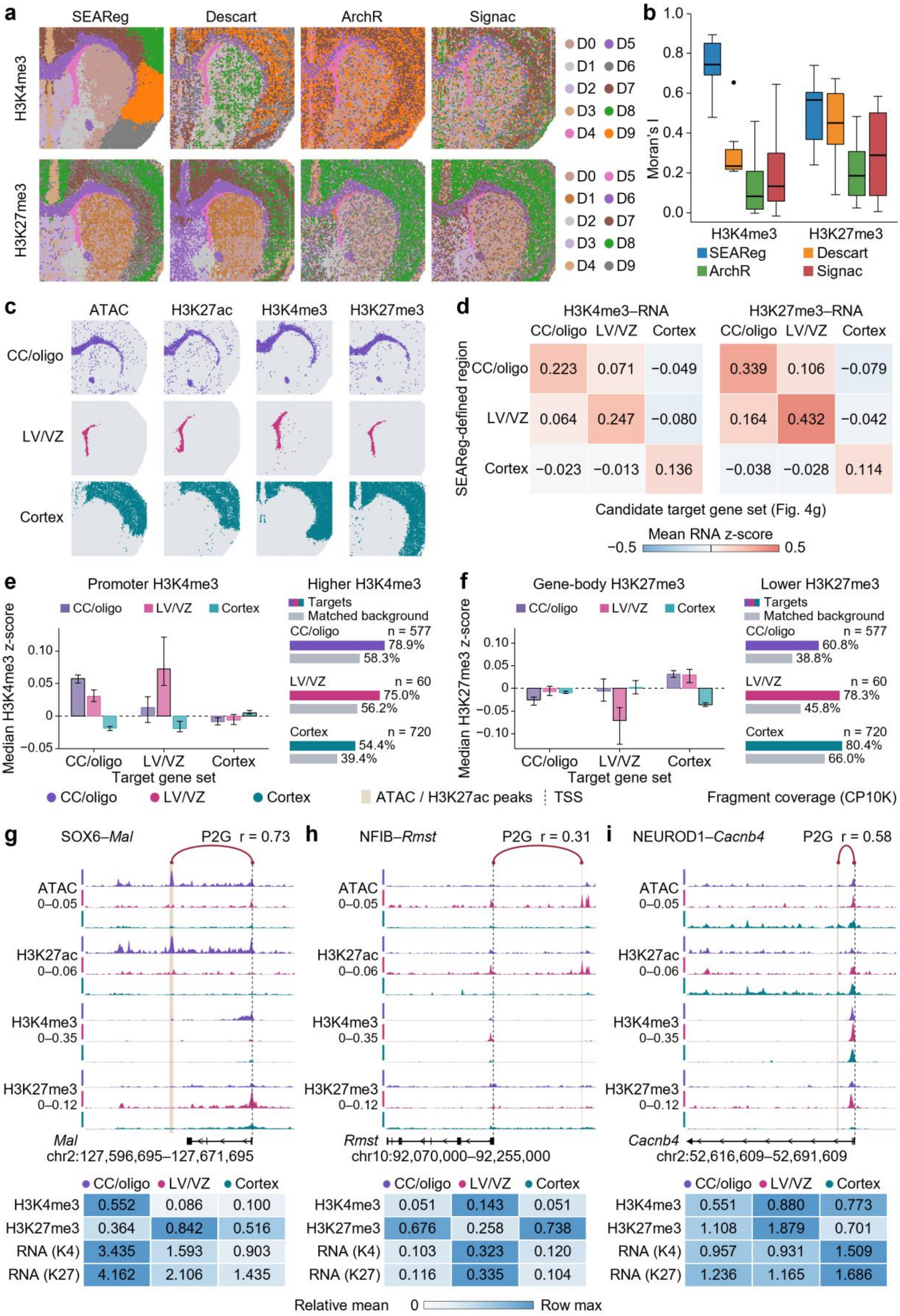


**Supplementary Fig. 6 | Spatial domains and candidate target gene profiles across four P22 mouse brain sections.**
**a**, Domains inferred independently for H3K4me3–RNA (9,548 spots) and H3K27me3–RNA

(9,752 spots) by four methods. Each section has ten domains per method. **b**, Moran’s I for binary domain membership on a directed six-nearest-neighbor graph. Boxes show quartiles and medians; whiskers extend to the most extreme observations within 1.5 interquartile ranges and points indicate outliers. **c**, CC/oligo, LV/VZ and cortex across four sections. In H3K4me3 and H3K27me3, CC/oligo corresponds to D5 and D6, respectively, and LV/VZ to D4 and D5. Cortex comprises A8–A11 in ATAC, H8–H9 in H3K27ac and D7–D9 in both additional sections. Gray marks other spots. **d**, Mean paired RNA z-scores by region (rows) and Fig. 4g target set (columns). Of the 577, 60 and 720 targets in CC/oligo, LV/VZ and cortex, respectively, 568, 58 and 716 were present in the H3K4me3 RNA matrix and all were present in the H3K27me3 RNA matrix. **e, f**, Promoter H3K4me3 (TSS ±2 kb, e) and gene-body H3K27me3 (f). Left, medians of regional mean z-scores with 95% intervals from 5,000 gene bootstraps. Outlines denote the source region. Excluding genes with zero variance left 576, 60 and 717 genes in e and 577, 60 and 717 in f. Right, fractions of all targets with higher H3K4me3 or lower H3K27me3 in the source region than in the other two pooled, using untransformed CP10K. Gray bars show the mean fractions for 20 matched controls per target. **g–i**, SOX6–*Mal*, NFIB–*Rmst* and NEUROD1–*Cacnb4* loci. Arcs indicate ATAC P2G links, shading spans the overlapping peak pair and dashed lines mark the TSS. Tracks show CC/oligo, LV/VZ and cortex from top to bottom on a common scale per assay. Numbers give regional mean histone CP10K or RNA log1p(CP10K) paired with H3K4me3 (K4) or H3K27me3 (K27). Blue intensity is relative to the row maximum. Quantification used the full *Cacnb4* gene body. Source data are in **Source Data Fig. 4**.

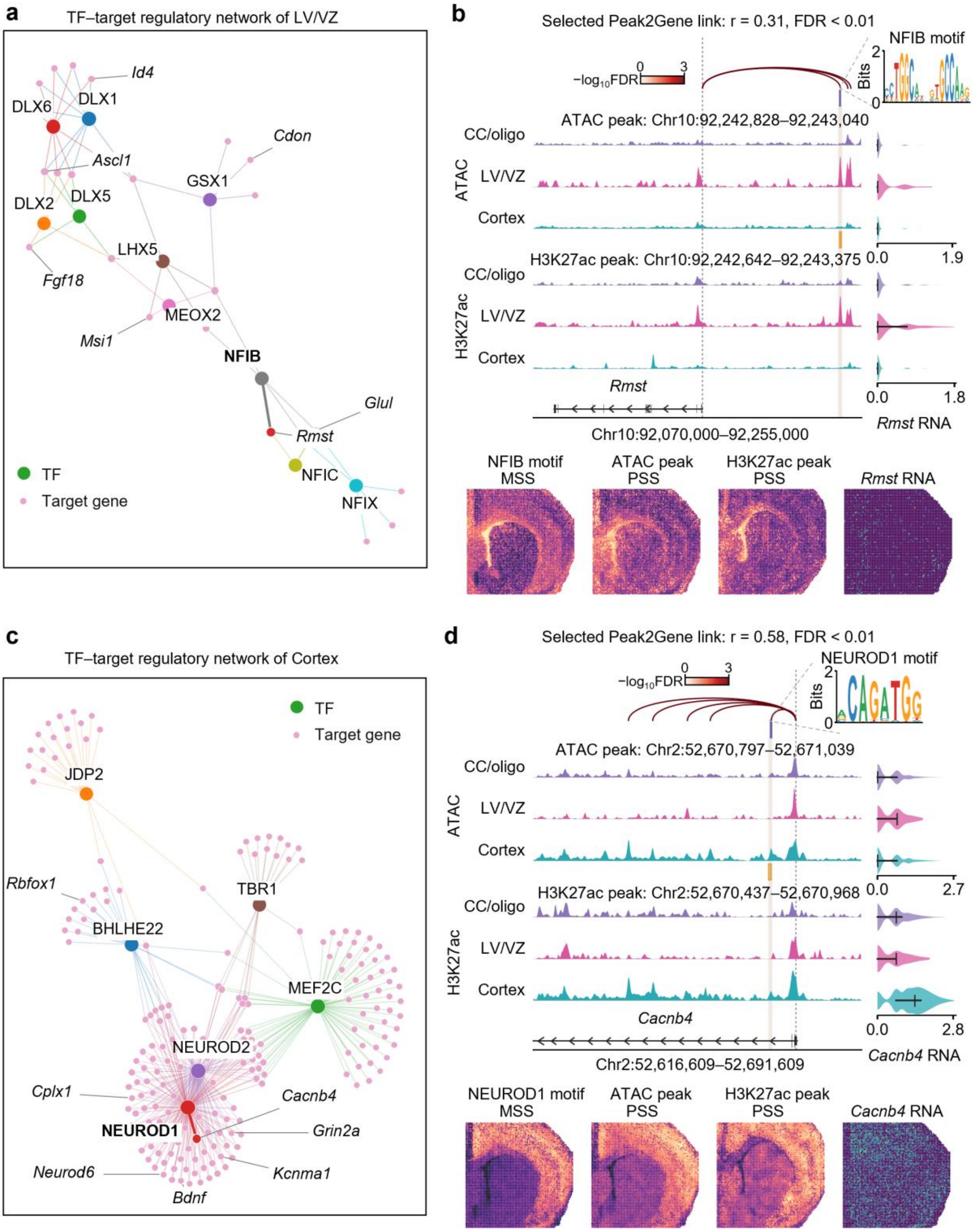


**Supplementary Fig. 7 | Regional candidate networks and representative P22 regulatory associations.**
**a**, **c**, Inferred regional TF–target regulatory networks for LV/VZ (**a**, 55 edges) and cortex (**c**, 360 edges; large nodes, TFs with NFIB and NEUROD1 in bold; small pink nodes, targets). **b**, **d**, Representative NFIB–enhancer–*Rmst* (**b**; $r = 0.31, FDR < 0.01$) and NEUROD1–enhancer–*Cacnb4* (**d**; $r = 0.58, FDR < 0.01$) loci illustrating concordant ATAC/H3K27ac tracks, Peak2Gene arcs ($-\log_{10} FDR$, capped at 3), JASPAR logos, target RNA violins, within-section z-scored MSS and PSS maps, and spatial maps of target RNA expression (**Methods**).

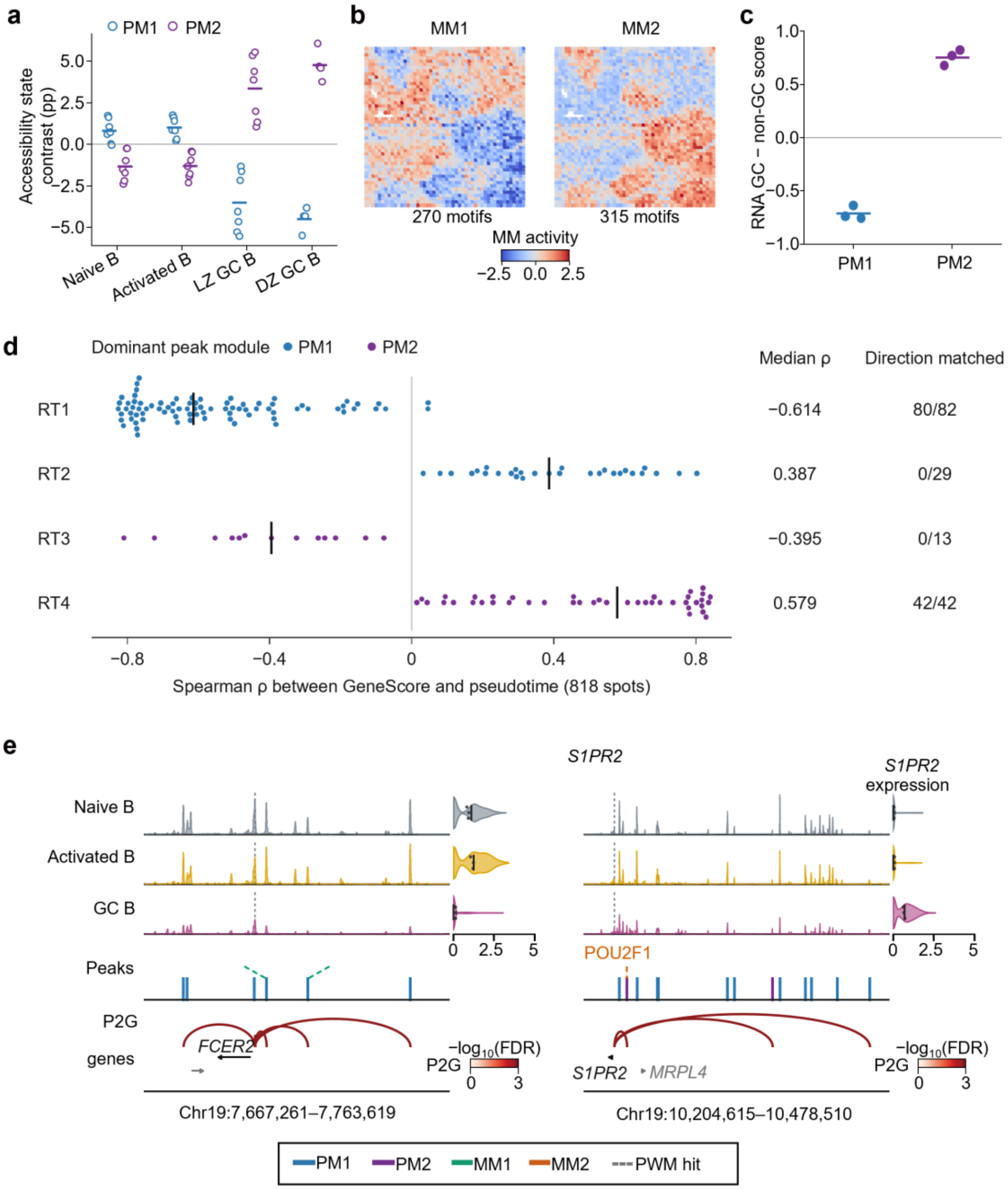



**Supplementary Fig. 8 | Donor evidence, motif modules and receptor trajectories in the human tonsil.**

**a**, Per-donor validation of PM1 and PM2 chromatin accessibility contrasts in external scATAC-seq across naive ($n = 7$ donors), activated/pre-GC ($n = 7$), LZ GC ($n = 7$) and DZ GC ($n = 4$) B cells (horizontal bars, donor means). **b**, Spatial organization of non-GC (MM1, 270 motifs) and GC-enriched (MM2, 315 motifs) motif modules across 2,488 tonsil spots. **c**, Per-donor validation of GC-minus-non-GC target-program expression contrasts in external scRNA-seq ($n = 3$ donors; horizontal bars, donor means). **d**, Directionality assessment of all 166 receptor-associated genes by ATAC GeneScore–pseudotime Spearman correlation across 818 spots, grouped by RT assignment and colored by dominant peak module (black bars, medians). **e**, Additional representative loci at *FCER2* (non-GC, RT1) and *S1PR2* (GC, RT4) illustrating module-specific peak ticks (all PM1 and PM2 peaks in the displayed window), P2G links, PWM motif matches and external scRNA-seq violins (points, donor means).

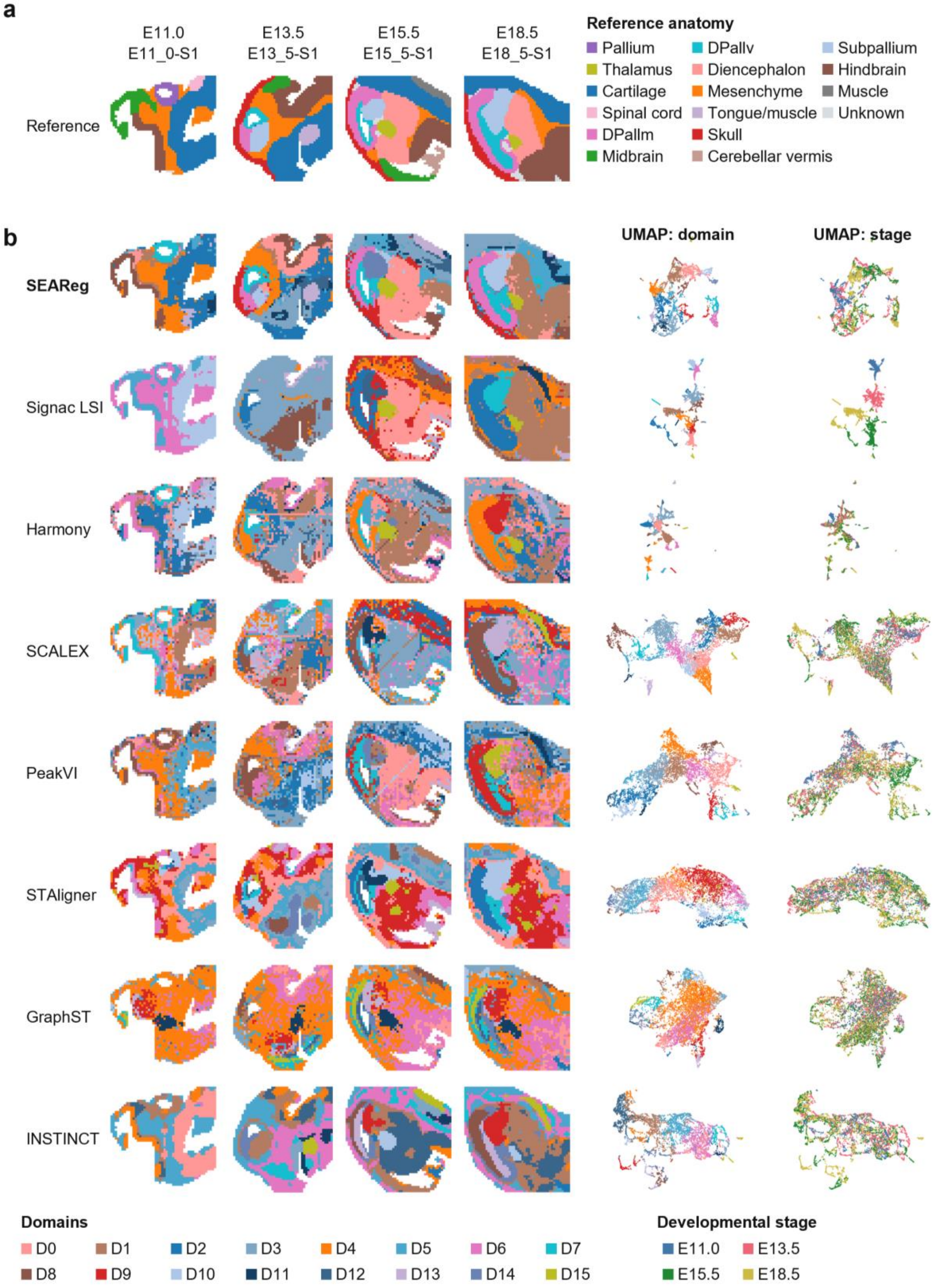



**Supplementary Fig. 9 | Eight-method spatial domain comparison across embryonic brain development.**
**a**, Reference anatomical annotations across E11.0 (1,263 spots), E13.5 (1,777), E15.5 (1,949) and E18.5 (2,129). **b**, Visual benchmarking of spatial domain partitions ($K = 16$) and joint spot UMAPs across all 7,118 spots for eight methods, colored by predicted domain (left) or developmental stage (right).

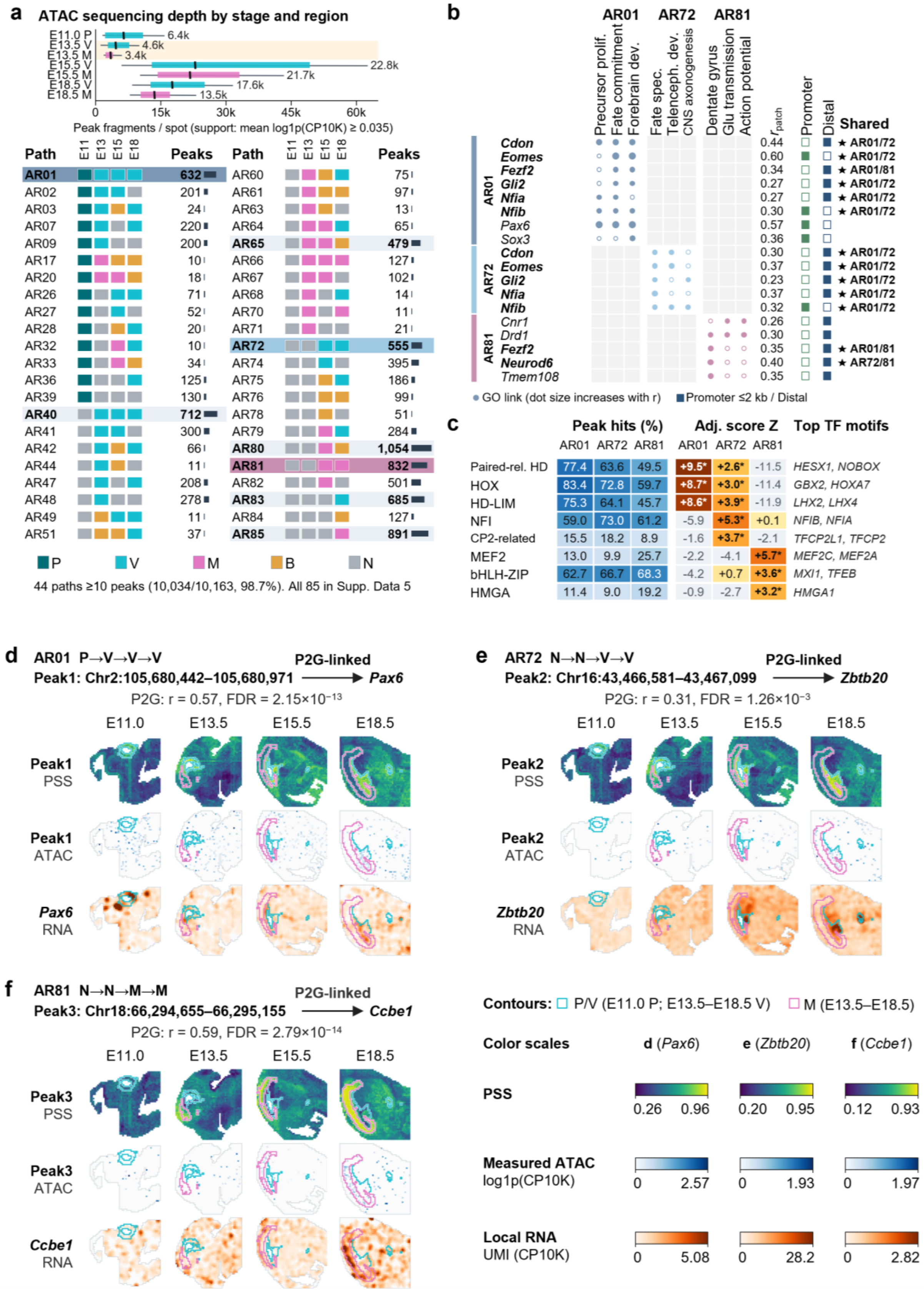


**Supplementary Fig. 10 | Pallial accessibility trajectories, functional contributors and locus evidence.**
**a**, Cross-stage sequencing-depth shift across seven pallial target groups (top; 818 spots; medians, IQRs and 10th–90th percentile whiskers) and catalog of all 44

trajectories with at least 10 peaks (bottom; 98.7% of study peaks). **b**, Representative target genes contributing to the **Fig. 6f** GO enrichments. Filled circles indicate GO term membership (open circles, non-membership), with size scaled by the spatial-patch partial correlation. Green filled squares distinguish promoter peaks overlapping the ±2-kb window around the target TSS from distal peaks (blue filled squares). Bold gene names and stars indicate P2G support in at least two of the three focal trajectories. **c**, Sequence-level regulator summary reporting peak hit rates, covariate-adjusted Rao score $Z$ values and representative motifs for the eight **Fig. 6f** JASPAR 2024 families (asterisks, one-sided BH-adjusted $q < 0.05$; **Methods**). **d–f**, Whole-section single-peak corroboration across 7,118 paired spots (E11.0–E18.5) for focal peaks at *Pax6* (**d**, AR01), *Zbtb20* (**e**, AR72) and *Ccbe1* (**f**, AR81), comparing single-peak PSS, measured ATAC accessibility and locally pooled RNA (**Supplementary Table 4**).

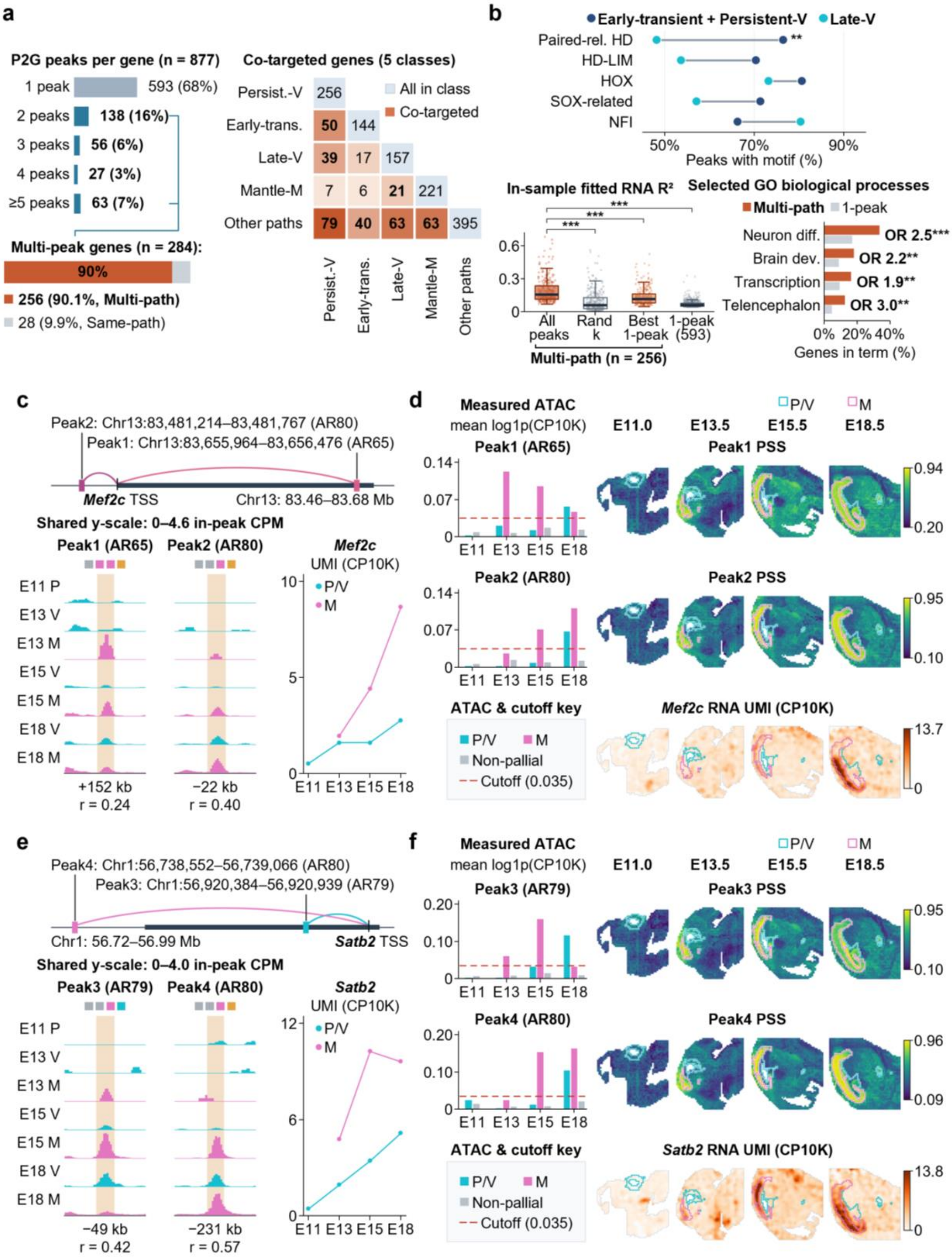


**Supplementary Fig. 11 | Divergent developmental timing and regional specificity among peaks linked to the same pallial gene.**
**a**, Peak–gene associations across accessibility trajectories for 877 pallial genes (left, classification of 284 multi-peak genes into 256 multi-path and 28 Same-path genes; right, co-targeting overlap across trajectory classes). **b**, Motif-family hit rates among distinct peaks of 46 shared genes comparing early-transient/persistent-V (23 + 75 peaks) versus late-V (56 peaks) classes (top; nominal two-sided Fisher’s exact tests,

*$P < 0.05$, **$P < 0.01$); in-sample RNA $R^2$ across 174 forebrain patches comparing all $k$ linked peaks, random peak-count-matched P2G sets (Rand $k$, 50 draws) and each gene’s best single peak for Multi-path genes ($n = 256$; two-sided paired Wilcoxon tests) alongside single-peak genes ($n = 593$; two-sided Mann–Whitney *U* test; boxes, medians and IQRs; whiskers, $1.5 \times IQR$; ***$P < 0.001$; bottom left); and neurodevelopmental GO enrichment in Multi-path versus single-peak genes (bottom right; nominal one-sided Fisher’s exact tests, **$P < 0.01$, ***$P < 10^{-6}$). **c**, **d**, Representative timing divergence between co-targeting peaks at *Mef2c* (Peak1, AR65, N→M→M→B; Peak2, AR80, N→N→M→B), showing *cis*-linkage arcs, ATAC tracks and regional pooled RNA (c) paired with stage–domain ATAC bars (gray bars pool all same-stage spots outside D6 and D7, and the dashed line marks the 0.035 cutoff), single-peak PSS and locally pooled RNA maps across 7,118 spots (d). Regional support required mean accessibility to meet this cutoff and exceed the pooled same-stage background mean, a positive embedding margin and detection in ≥3 spots. **e**, **f**, Representative regional divergence at *Satb2* displayed as in **c**, **d**: Peak3 (AR79, N→N→M→V) shifts from M support at E15.5 to V-only support at E18.5, whereas Peak4 (AR80, N→N→M→B) expands from M to B support at E18.5.

### Supplementary Tables

#### Supplementary Table 1 | Summary of datasets, model graph dimensions and domain counts

| Dataset | Spots | Peaks modeled | Motifs modeled | Training epochs | $K$ |
| --- | --- | --- | --- | --- | --- |
| E13 ATAC–RNA | 2,187 | 25,422 | 839 | 300 | 13 |
| P22 ATAC | 9,215 | 110,386 | 852 | 500 | 13 |
| P22 H3K27ac | 9,370 | 84,998 | 852 | 500 | 11 |
| P22 H3K4me3 | 9,548 | 20,959 | 814 | 500 | 10 |
| P22 H3K27me3 | 9,752 | 60,773 | 858 | 500 | 10 |
| Tonsil | 2,488 | 25,186 | 836 | 500 | 3 |
| Developmental (four sections) | 7,118 | 120,380 | 0 | 500 | 16 |
| E13 ATAC-seq (50 µm) | 2,275 | 31,284 | 844 | 300 | 17 |

All models learned 64-dimensional node embeddings. In the human tonsil, 25,186 of 25,362 input peaks entered the model graph. The four developmental sections comprised 1,263 (E11.0), 1,777 (E13.5), 1,949 (E15.5) and 2,129 (E18.5) spots; all 7,118 spots entered joint training, 7,037 annotated spots entered benchmark scoring, and 7,118 paired ATAC–RNA spots entered accessibility trajectory and locus analyses. For single-section motif-informed models, identical peak–motif hit columns were collapsed into a single representative motif node.

### Supplementary Table 2 | Core optimization, sampling and graph settings

| Parameter | E13 ATAC–RNA | P22 ATAC | P22 H3K27ac | Tonsil | Four-stage | E13 ATAC-seq (50 µm) |
| --- | --- | --- | --- | --- | --- | --- |
| Training seed | 1234 | 1234 | 1234 | 1234 | 1234 | 1234 |
| Learning rate | 0.001 | 0.001 | 0.001 | 0.001 | 0.001 | 0.001 |
| Spot–peak $L_2\,\lambda$ | 0.001 | 0.001 | 0.001 | 0.001 | 0.001 | 0.001 |
| Motif $L_2\,\lambda_M$ | 0.00001 | 0.00001 | 0.00001 | 0.00001 | 0 | 0.00001 |
| Motif-degree $\alpha$ | 0.5 | 0.5 | 0.5 | 0.5 | 0 | 0.5 |
| Shards | 10 | 50 | 30 | 10 | 10/10/20/20 | 20 |
| Negatives per positive | 10 | 10 | 10 | 10 | 5 | 10 |
| Negative refresh (epochs) | 5 | 10 | 10 | 5 | 5 | 5 |
| Reshard interval (epochs) | 100 | 100 | 100 | 100 | 100 | 100 |
| Radius multiplier | 4 | 3 | 3 | 4 | 4 | 4 |
| Configured spatial $\gamma_s$ | 0.5 | 0.5 | 0.5 | 0.2 | 0.3 | 0.5 |
| Configured motif $\gamma_m$ | 0.1 | 0.1 | 0.1 | 0.1 | 0 | 0.1 |
| Adam weight decay | 0 | 0 | 0 | 0 | 0 | 0 |
| First-layer correction | off | off | off | off | Adaptive depth gate | off |

All production models were trained on 100% of observed spot–peak edges (except the 80%/10%/10% held-out link prediction benchmark in Supplementary Fig. 2f,g) using Adam ($\text{betas} = (0.9, 0.999)$, $\varepsilon = 10^{-8}$, $\text{weight decay} = 0$; **Methods** and **Supplementary Note 2**). Here $\lambda$ and $\lambda_M$ denote spot–peak and motif $L_2$ regularization weights, $\alpha$ is the motif-degree exponent, $\gamma_s$ and $\gamma_m$ are configured spatial and motif residual multipliers (main-text **equation (2)**). The P22 H3K4me3 and H3K27me3 models used the P22 H3K27ac settings except that both spatial multipliers were 0.3 and the numbers of shards were 30 and 20, respectively.

### Supplementary Table 3 | Shared and single-stage reference-structure evaluation for Fig. 6b

| Reference structure | LSI | Harmony | SCALEX | PeakVI | STAligner | GraphST | INSTINCT | SEAReg |
|---|---|---|---|---|---|---|---|---|
| **Shared reference structures: cross-stage transfer $F_1$** | | | | | | | | |
| Cartilage | 0.4879 | 0.5887 | 0.5920 | 0.7527 | 0.6727 | 0.4457 | 0.5167 | **0.8026** |
| DPallm | 0.6402 | 0.6014 | 0.6672 | 0.3481 | 0.4762 | 0.2483 | 0.6524 | **0.6979** |
| DPallv | 0.0184 | 0.0429 | 0.0095 | 0.0879 | 0.3760 | 0.1855 | 0.1559 | **0.7319** |
| Diencephalon | 0.0000 | 0.0283 | 0.1352 | 0.0513 | **0.1817** | 0.0000 | 0.0808 | 0.0693 |
| Hindbrain | 0.1389 | 0.4588 | 0.3290 | 0.3248 | 0.5046 | 0.4907 | 0.3880 | **0.5232** |
| Mesenchyme | 0.0138 | **0.4270** | 0.2254 | 0.3741 | 0.1079 | 0.0000 | 0.1686 | 0.3523 |
| Midbrain | 0.0000 | 0.0000 | 0.0000 | **0.1197** | 0.0000 | 0.0000 | 0.0000 | 0.0000 |
| Skull | 0.0000 | 0.0000 | 0.1197 | 0.0000 | 0.0000 | 0.0223 | 0.0000 | **0.6209** |
| Subpallium | 0.0067 | 0.4100 | 0.4692 | 0.0100 | 0.1986 | 0.1440 | 0.4863 | **0.7580** |
| Thalamus | 0.8562 | 0.8709 | 0.0000 | 0.0000 | 0.0000 | 0.0000 | **0.8799** | 0.8651 |
| **Single-stage reference structures: recovery $F_1$** | | | | | | | | |
| Cerebellar vermis (E15.5) | 0.4713 | 0.4746 | 0.3471 | 0.3301 | 0.6164 | 0.2570 | 0.5882 | **0.7571** |
| Muscle (E15.5) | 0.7704 | 0.6984 | 0.3779 | 0.4535 | 0.7313 | 0.7463 | **0.8227** | 0.8219 |
| Pallium (E11.0) | 0.2687 | 0.7286 | 0.3373 | 0.3745 | 0.6087 | 0.1585 | 0.4806 | **0.8903** |
| Spinal cord (E11.0) | 0.1527 | 0.2489 | 0.2275 | 0.2243 | 0.3143 | 0.2727 | 0.2805 | **0.5714** |
| Tongue/muscle (E13.5) | 0.2832 | 0.4151 | 0.4478 | 0.5155 | 0.6441 | 0.1718 | 0.7213 | **0.7883** |
| **Group means and overall score** | | | | | | | | |
| Shared-structure mean | 0.2162 | 0.3428 | 0.2547 | 0.2069 | 0.2518 | 0.1536 | 0.3329 | **0.5421** |
| Single-stage mean | 0.3893 | 0.5131 | 0.3475 | 0.3796 | 0.5829 | 0.3213 | 0.5787 | **0.7658** |
| Overall mean (**Fig. 6b** x-axis) | 0.3027 | 0.4280 | 0.3011 | 0.2932 | 0.4174 | 0.2375 | 0.4558 | **0.6540** |

Each score uses the $K = 16$ partition across the 7,037 spots with known reference annotations (bold, highest $F_1$ in each row). Shared-structure transfer averages one-versus-rest $F_1$ across stages where each of the ten shared labels occurs (evaluating held-out reference annotations using the unique most frequent reference label from the other stages, abstaining on ties or unmatched domains), then averages the ten labels equally. Single-stage recovery maximizes $F_1$ over unions of complete domains for each of five stage-specific labels, and the overall score (**Fig. 6b** *x*-axis) weights the shared and single-stage means equally.

### Supplementary Table 4 | Summary of chromatin and RNA signal normalizations across figures

| Modality & role | Notation | Definition / denominator | Figures | Analytical rationale |
| --- | --- | --- | --- | --- |
| SEAReg graph input | Binary incidence ($B_{ip}$) | $\mathbb{1}(X_{ip} > 0)$ across modeled peaks | **Figs. 1–6**; **S1–S11** | Robust to extreme sparsity and spot-to-spot depth variation |
| Single-peak spatial detection | Binary accessibility (0/1) | Observed peak presence (count > 0) vs absence (0) | **Figs. 2i, 3f–g**; **S2d**, **S3h** | Direct comparison of sparse raw model input against continuous SEAReg PSS |
| Measured peak ATAC | log1p(CP10K) | $\ln(1 + 10^4 \times \text{count} / L_{\text{peak}})$ across modeled peaks | **Fig. 6e**; **S10d–f**, **S11d,f** | Accounts for spot and cross-stage sequencing-depth differences with variance stabilization |
| Measured raw H3K27ac (S5d) | log1p(CP10K) | $\ln(1 + 10^4 \times \text{count} / L_{\text{raw}})$ across all 87,043 measured input H3K27ac peaks | **S5d** | Normalizes raw H3K27ac counts to full per-spot input library before overlap-weighted contrast |
| Paired E13 ATAC | Input-peak CP10K | Scale per spot by 10,000 / total counts across 25,475 input peaks before filtering. | **Fig. 2h, S2h, S4e,f** | Count each overlapping fragment once for S2h. Weight 50-bp track counts by fragment multiplicity. |
| P22 histone signals | CP10K | Genome-wide fragments per 10,000 per spot. Promoter H3K4me3 and gene-body H3K27me3. | **S6e–i** | Regional means and gene-wise z-scores use unsmoothed counts. |
| Browser tracks (E13 ATAC-only and P22) | Whole-genome CP10K | 50-bp (E13) or 500-bin smoothed (P22) fragments per 10,000 whole-genome fragments | **Fig. 4j, S3g, S6g–i, S7b,d** | Comparable domain-level fragment coverage within single tissue sections |
| Browser tracks (tonsil scATAC) | Donor-balanced Tn5 CPM | 100-bp Tn5 insertions per $10^6$, averaged equally across donors | **Fig. 5j**; **S8e** | Prevents donors with higher cell counts from dominating external reference tracks |
| Browser tracks (four-stage brain) | in-peak CPM | 50-bp fragment endpoints per $10^6$ total in-peak endpoints (120,380 peaks). For **S11c,e**, a five-bin sliding mean gives a 250-bp footprint. | **Fig. 6g**; **S11c,e** | Normalizes to stage- and domain-specific totals of in-peak fragment endpoints |
| Within-section RNA display | log1p(raw counts) | ln(1 + raw RNA count); gene-wise z-scored across domains in dot plots | **Figs. 2e,h, 3f–g, 4j**; **S1**, **S2i–j**, **S4e–f**, **S7b,d** | Preserves directly observed single-spot count distributions within one section |
| Cross-section / external RNA | log1p(CP10K) / log1p(CPM) | $\ln(1 + 10^4 \times \text{count} / L_{\text{RNA}})$; log1p(CPM) for tonsil control-gene matching | **Figs. 4e,g, 5g,i,j**; **S5a,e**, **S6d,g–i, S8c,e** | Aligns library depth across independent sections and multi-donor scRNA-seq |
| Developmental regional / local RNA | Linear UMI (CP10K) | $10^4 \times \Sigma\text{UMI}_{\text{gene}} / \Sigma\text{UMI}_{\text{lib}}$ (local maps use Gaussian kernel + 500-UMI offset) | **Fig. 6g**; **S10d–f**, **S11c–f** | Summarizes both regional and local estimated UMI counts (reconstructed from normalized RNA) on a linear scale, with a stabilizing denominator for local maps |
| Unimodal ATAC gene activity | ArchR GeneScore | $\log_2(\text{GeneScore} + 1)$ unimputed (**S3g**); LSI-smoothed z-scores / ρ (**Fig. 5**, **S8d**) | **Fig. 5f,h**; **S3g**, **S8d** | Chromatin-based gene activity proxy where paired spatial RNA is absent |

Throughout the manuscript, $\text{log1p}(\text{x})$ denotes $\ln(1 + \text{x})$. Within-feature *z*-scores are standardized along the axis specified in each figure legend (across domains, spatial bins, spots or within each section). Full dataset-specific parameters are detailed in **Methods**.

#### Supplementary Data

**Supplementary Data 1** | Supplementary_Data_1_Embryo_Submission.xlsx — E13 ATAC–RNA and 50-µm E13 ATAC-seq domain, motif, held-out link prediction and locus tables.

**Supplementary Data 2** | Supplementary_Data_2_Modules_RNA_Submission.xlsx — Forebrain D9–D7 interface motif–peak pair memberships and module summaries.

**Supplementary Data 3** | Supplementary_Data_3_Brain_Networks_Submission.xlsx — P22 brain spatial correspondence, enhancer candidates, GO tests and TF–target networks. Source Data Fig. 4 also contains the H3K4me3 and H3K27me3 results for Supplementary Fig. 6.

**Supplementary Data 4** | Supplementary_Data_4_Tonsil_Submission.xlsx — Human tonsil peak/motif modules, state contrasts, receptor trajectories and P2G catalogs.

**Supplementary Data 5** | Supplementary_Data_5_Developmental_Paths_Submission.xlsx — Developmental benchmarks, 85 accessibility trajectories, peak support, P2G, all 19,392 GO biological-process tests (GO_P2G_all_tests), motif tests and **S9–S11** plot data.

#### Supplementary References


1. Deng, Y. *et al.* Spatial profiling of chromatin accessibility in mouse and human tissues. *Nature* **609**, 375–383 (2022).
2. Schep, A. motifmatchr: fast motif matching in R. R package version 1.26.0. Bioconductor https://doi.org/10.18129/B9.bioc.motifmatchr (2024).
3. Rauluseviciute, I. *et al.* JASPAR 2024: 20th anniversary of the open-access database of transcription factor binding profiles. *Nucleic Acids Res.* **52**, D174–D182 (2024).
4. Wolf, F. A., Angerer, P. & Theis, F. J. SCANPY: large-scale single-cell gene expression data analysis. *Genome Biol.* **19**, 15 (2018).
5. Csárdi, G. & Nepusz, T. The igraph software package for complex network research. *InterJournal Complex Syst.* **1695**(2006).
6. Blondel, V. D., Guillaume, J.-L., Lambiotte, R. & Lefebvre, E. Fast unfolding of communities in large networks. *J. Stat. Mech.* **2008**, P10008 (2008).
7. Chen, X. *et al.* Descart: a method for detecting spatial chromatin accessibility patterns with inter-cellular correlations. *Genome Biol.* **25**, 322 (2024).
8. Stuart, T., Srivastava, A., Madad, S., Lareau, C. A. & Satija, R. Single-cell chromatin state analysis with Signac. *Nat. Methods* **18**, 1333–1341 (2021).
9. Granja, J. M. *et al.* ArchR is a scalable software package for integrative single-cell chromatin accessibility analysis. *Nat. Genet.* **53**, 403–411 (2021).
10. Moran, P. A. P. Notes on continuous stochastic phenomena. *Biometrika* **37**, 17–23 (1950).
11. Rey, S. J. & Anselin, L. PySAL: a Python library of spatial analytical methods. *Rev. Reg. Stud.* **37**, 5–27 (2007).
12. McInnes, L., Healy, J., Saul, N. & Großberger, L. UMAP: Uniform Manifold Approximation and Projection. *J. Open Source Softw.* **3**, 861 (2018).
